# Transferable hippocampal map-like knowledge representations between abstract and spatial domains

**DOI:** 10.64898/2026.12.18.775131

**Authors:** Mariachiara Esposito, Marta Rodríguez Aramendía, Raphael Kaplan

## Abstract

Learning relations between stimuli in the form of a cognitive map is thought to underlie flexible inference in numerous tasks. Cognitive maps are primarily linked to hippocampal coding of spatial relations in a variety of species and an emerging literature has uncovered hippocampal map-like representations of abstract knowledge. Despite this converging evidence, whether people can flexibly transfer map-like knowledge representations between spatial and non-spatial tasks is unknown. Moreover, it’s unclear if this type of hippocampal and medial prefrontal cortex(mPFC) cross-domain generalization could occur without needing the spatial domain to facilitate learning of the abstract one. We test if human hippocampal and mPFC map-like knowledge representations can be flexibly transferred between spatial and abstract domains. In interleaved neuroimaging tasks, participants viewed paintings to infer two abstract attributes or their spatial location in a gallery, where paintings sometimes conserved the same relative position in both tasks. Crucially, neuroimaging analyses focused on painting cues, which were perceptually the same across tasks. Participants flexibly learned stimulus position knowledge in both domains without exhibiting any spatial primacy effects. Testing for common map-like distance representations, the hippocampus and mPFC represented Euclidean distances similarly for abstract and spatial tasks. Isolating cross-domain generalization of map-like knowledge representations, the mPFC and hippocampus signaled relative locations similarly across both maps, where the hippocampus represented cue stimuli that conserved their relative position between domains. Together, these results highlight how putatively spatial hippocampal representations of relative position can be repurposed, alongside mPFC generalization signals, to support flexible knowledge transfer.

## Introduction

Humans have the remarkable ability to flexibly reutilize past experience to adapt to novel situations. This cognitive ability to transfer knowledge putatively relies on abstracting, recomposing, and generalizing past experiences[1]. A representational format ideally suited for this type of knowledge transfer are cognitive maps[2], which maintain the relative position of different locations or concepts in a physical or metaphorical space. Notably, most neuroscience research on cognitive maps has primarily come from measurements from spatially-modulated neurons in the hippocampal formation[3–6], but there is a growing body of neural evidence for hippocampal-entorhinal mapping of non-spatial relations[7–12]. The emergence of abstract cognitive maps portends a more general function for hippocampal cognitive maps in the flexible transfer of relational knowledge between cognitive domains[13–15]. However, evidence for transfer of hippocampal map-like knowledge representations between abstract and spatial tasks in humans is missing.

Clues for how human hippocampal cognitive maps could facilitate transfer of knowledge representations between non-spatial and spatial domains come from place and grid cell recordings in rodents by Aronov and colleagues[9]. The authors measured hippocampal-entorhinal spatially-modulated neurons when rodents explored an environment and then performed a task that required holding down a lever to manipulate(i.e., navigate) sound along a continuous frequency axis[9]. Highlighting evidence for map-like neural coding facilitating spatial to abstract knowledge transfer, they observed discrete hippocampal place cell firing fields both at specific sound frequencies and spatial locations. Theoretical models have built on these findings to provide a mechanistic explanation how relational knowledge can be transferred to any situations where the same rules apply[16, 1]. These models are characterized by abstracted knowledge representations that are stored separately and maintain compositionality, meaning knowledge can be flexibly recombined to encode novel experiences[17]. The primary strength of compositionality and abstraction in the hippocampal formation is that it affords coding of generalized relational knowledge across spatial and non-spatial domains[16]. Moreover, subsequent empirical work in the rodent homologs of the hippocampal formation(including the entorhinal cortex) and medial prefrontal cortex(mPFC) suggests that these regions guide map-like knowledge transfer[18,19]. In humans, there is behavioral data supporting the idea that compositionality helps flexibly combine new relational structures that have never been experienced together[20, 21]. In parallel, neural evidence supporting these behavioral findings has also highlighted the importance of mPFC and hippocampus in compositionality[22–24]. Yet, a critical current limitation is the lack of empirical evidence demonstrating transfer of knowledge representations between spatial and non-spatial cognitive maps.

An ample experimental psychology literature investigating the deployment of domain general learning strategies to complete different cognitive tasks points towards how map-like knowledge transfer between spatial and non-spatial domains could function[25; see 26 for review]. One characteristic of these approaches is that most transfer tasks require extensive training that rely upon a wider frontoparietal brain network[27], which doesn’t necessarily engage hippocampal or mPFC generalization computations. Despite the dearth of hippocampal-mPFC map-like knowledge transfer literature, a relationship in learning spatial and non-spatial behavioral tasks has been observed[see 28 for review]. Still, a factor complicating the study of extrapolating cognitive computations between spatial and non-spatial domains are scaffolding effects, where spatial learning unidirectionally influences performance in a variety of tasks in other cognitive domains[29–36]. Consequently, there is a lack of studies testing knowledge transfer between spatial and non-spatial cognitive domains without spatial scaffolding effects. Notably, this absence of mutually facilitative spatial and abstract tasks might explain the dearth of specific hippocampal-medial prefrontal evidence for this sort of knowledge transfer.

Several features of cognitive maps in the hippocampus and mPFC provide building blocks for knowledge extrapolation between different cognitive domains related to their putative roles in compositionality, abstraction, and generalization[1]. There is an emerging literature in both model organisms and humans underscoring the important role of the hippocampus in generally mapping sequential position[37]. More specifically, the hippocampus can pre-assign neural codes to specific abstract cognitive variables like trajectory position[38, 39], lap number in an arena running task[40], or stimulus position in a sequence[41]. Consequently, conserving abstracted position information could facilitate transfer of knowledge representations between different tasks. In parallel, the mPFC is thought to assimilate conjunctive representations of commonalities across different task structures[42] and events[43], where the mPFC could reduce the dimensionality of task demands to act as a pointer towards abstracted hippocampal knowledge representations[44]. Taken together, this mounting evidence implicates the human hippocampus and mPFC as both playing potentially important, but distinct, roles in cross-domain generalization for abstract and spatial cognitive maps.

Here, we were interested if knowledge representations could be transferred between abstract and spatial cognitive maps without spatial (or abstract) scaffolding effects. We tested the role of the hippocampus and mPFC in generalized map-like knowledge across spatial and abstract domains. Specifically, whether these regions’ roles could be differentiated. We hypothesized that if abstract and spatial map-like knowledge acquisition tasks were equally difficult that we’d observe flexible learning in both domains without scaffold effects. Given its role in maintaining abstracted position codes[38–40], we predicted that the hippocampus would selectively represent the conserved stimulus positions between spatial and abstract cognitive maps. Building on its known role in task representations[44], we believed the mPFC would more broadly reflect relevant task structure(e.g., instructions for a given run, novelty of a painting’s relative position, or identity between runs, etc). To test map-like knowledge transfer between abstract and spatial domains, we developed a functional magnetic resonance imaging(fMRI) paradigm that requires participants to separately learn paintings’ physical location within a virtual art gallery and their abstract attributes. Abstract attributes were based on two variables, which were each painting’s realism and brightness as determined by mean ratings provided by an independent sample of online participants. These attribute ratings allowed us to reduce training demands and make the abstract knowledge acquisition task comparable in difficulty to the spatial memory task. Unbeknownst to participants, some paintings’ relative physical location and abstract 2D relative location were the same in both domains, while others’ changed(Fig. 1). As an additional control, some novel paintings reused familiar relative locations from the previous domain, while the other half of novel paintings didn’t. Therefore, we could test for evidence of location knowledge transfer between physical and abstract spaces for the same painting stimulus coordinates that either changed or maintained their identity.

**Figure 1.**
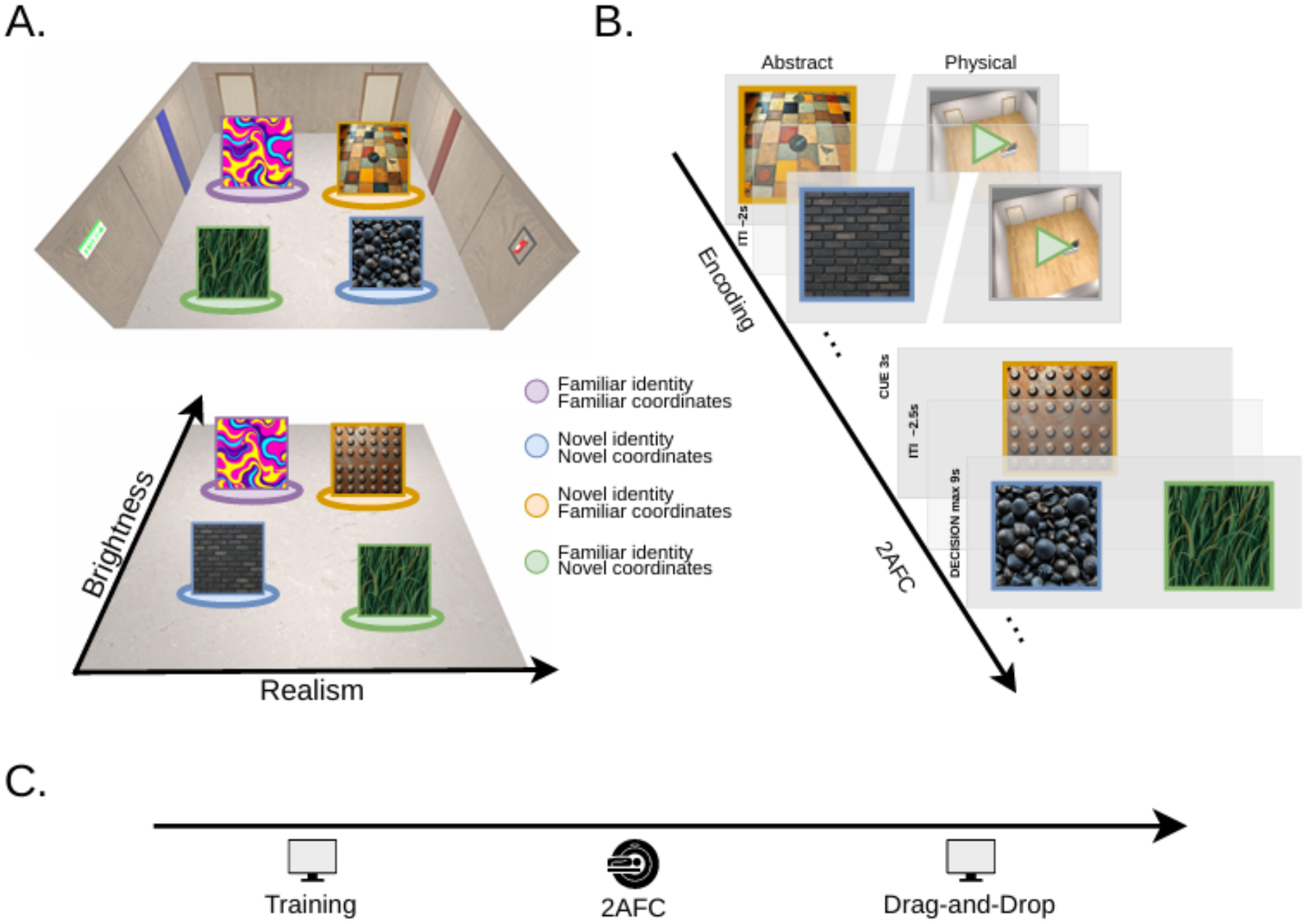
Experiment. **A**. The physical(top) and abstract(bottom) 2D art gallery spaces used in the experiment. In the physical representation of the art gallery, paintings were arranged along different 2D spatial coordinates on the floor of a 3D-rendered gallery. In the abstract space, paintings were positioned along two abstract dimensions of realism (x-axis) and brightness(y-axis). Colors denote the four experimental conditions relating to the novelty of painting identity and coordinates across runs: familiar identity/familiar coordinates(purple), novel identity/novel coordinates(blue), novel identity/familiar coordinates(orange), and familiar identity/novel coordinates(green). **B**. Trial structure for the abstract and physical fMRI tasks. During the encoding phase, participants were presented with each painting individually. For abstract space encoding, they determined its realism and brightness, while volunteers remembered its location in the art gallery for physical space encoding. After an encoding block, participants were first cued for 3s with a painting. After a ∼2.5s intertrial interval(ITI), they were presented with two other paintings as choice options and chose which one was more similar in both attributes(abstract) or closer in distance(physical) to the cued painting. The experimental conditions and all reported fMRI analyses are for the 3s cue trials. **C.** Experimental timeline, consisting of training, the fMRI task, and a surprise post-fMRI drag-and-drop stimulus placement task for abstract and physical spaces respectively.

## Results

### Abstract and spatial knowledge transfer task

Prior to fMRI scanning, participants were trained to infer realism and brightness ratings based on the mean rating criteria of independent raters and learn to perform both tasks. Subsequently during scanning, participants would begin with either a spatial or abstract run with subsequent task runs being interleaved, where they would need to encode paintings’ spatial location within the gallery, or abstract realism and brightness attributes, one painting at a time. For both tasks, encoding blocks would always be followed by a choice block where participants would be presented with the same visual stimuli by having a cue painting and after a brief intertrial interval(ITI), need to make a forced-choice on which of two paintings was most similar to the cue in abstract attributes, or closer in spatial location. Crucially, only encoding blocks and instructions distinguished spatial and abstract task runs, since cue paintings were presented in the same way in both task runs to avoid visual confounds. Cue paintings belonged to one of four trial types(Fig. 1), a novel painting that hadn’t be used in the previous run in a novel location(no identity or location transfer), a familiar painting from the previous run in a novel location(identity transfer without location transfer), a novel painting in a familiar location from the previous run(location transfer without identity transfer), and a familiar painting in a familiar location(location and identity transfer). After scanning, participants then performed a surprise drag-and-drop task, first placing the paintings one at a time in the relative locations at the abstract space to avoid spatial scaffolding, and then placing the paintings in their respective spatial locations in the art gallery.

### Behavioral Results

Participants were correct on a mean of 64.6% of trials(SD=8.3%) with a mean reaction time(RT) of 2.51s (SD=1.48). In the physical space, participants achieved a mean accuracy of 63.7%(SD =7.4%), whereas in the abstract space, mean accuracy was 68.6% (SD=9.04%). Testing if performance differed between the abstract and spatial tasks, we conducted a repeated-measures t-test, which revealed no significant difference in accuracy(t(34)=1.47,p=.15). Performance was analyzed separately for the spatial-first and abstract-first counterbalancing order. In the spatial-first run order, participants achieved a mean accuracy of 67.45%(SD =7.61%), whereas in the abstract-first run order, mean accuracy was 65.86%(SD=4.57%). We then investigated spatial scaffolding effects by comparing performance for these two run orders. Specifically, we hypothesized that if spatial thinking facilitated performance of both tasks, participants who completed the spatial task first would demonstrate higher overall task accuracy. However, there was no significant difference in overall performance based on run order(t(33)=1.48, p=.16).

To rule out scaffolding effects on the trial-level, we also investigated task domain order effects in a trial-level logistic mixed-effects model predicting accuracy from Euclidean distance, task space (abstract vs. physical), run order (abstract-first vs. physical-first), and their interactions, with by-participant random intercepts and random slopes for Euclidean distance, space, and their interaction, and a random intercept for trial. Euclidean distance was a significant predictor of accuracy (β = 0.29, SE = 0.12, 95% CI [0.06, 0.53], p = .014). Neither task space (β = -0.34, SE = 0.24, 95% CI [-0.82, 0.13], p = .158) nor run order (β = -0.29, SE = 0.26, 95% CI [-0.81, 0.22], p = .264) was significant, and no interaction reached significance, including Euclidean distance × order (β = 0.17, SE = 0.16, 95% CI [-0.14, 0.49], p = .283), space × order (β = 0.19, SE = 0.43, 95% CI [-0.66, 1.04], p = .664), and the three-way interaction (β = 0.16, SE = 0.22, 95% CI [-0.28, 0.59], p = .474; supplementary figure 4). Therefore, accounting for trial-level variability, we found no evidence that presentation order affected accuracy.

Following the fMRI experiment, we then confirmed if participants retained a representation of the abstract and physical relative position of each painting during the drag-and-drop task. Of the 35 participants, 34 placed the paintings in the correct quadrants in their respective space at levels above chance performance(25% chance level, tested with 1,000 placement permutations), which achieved a mean drag-and-drop placement accuracy of 56.8%(SD = 14.13%). Given the subjective nature of realism and brightness ratings, participants’ abstract placements were compared to abstract coordinates derived from the independent ratings collected in a separate initial validation sample(n=81; see Materials and Methods). Participants’ placements were positively correlated with the validation 2D configuration(mean Spearman’s r =0.48), exceeding chance levels as determined by permutation testing(1,000 permutations, p<.001; see Materials and Methods and Supplementary Fig. 2). This confirmed that participants’ abstract placements were consistent with the predefined 2D painting space derived from independent ratings that informed our task.

Testing if there were spatial scaffolding effects in placement accuracy revealed no significant difference between participants who completed the physical versus abstract space first during the fMRI experiment(t(34)=0.39, p=.70). Participants in the spatial-first run order achieved a mean placement accuracy of 57.6%(SD=12.9%), whereas those in the abstract-first run order achieved a mean accuracy of 56.1%(SD=11.2%). Confirming the relationship between fMRI experiment and post-fMRI drag-and-drop performance, two-alternative forced-choice(2AFC) accuracy was positively correlated with overall placement accuracy in the drag-and-drop task(Spearman’s rho=.56, p<.001). This correlation indicates that participants who were accurate in their choices in the fMRI task also had better memory for the respective relative abstract or spatial 2D location of the paintings.

To further examine whether identity and/or coordinate transfer influenced placement precision, we then conducted a logistic mixed-effects regression with correct quadrant placement as the dependent variable and a random intercept per participant:

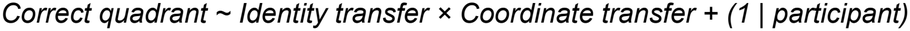

The analysis revealed no significant main effect of identity transfer(beta=0.056, p=.813) or coordinate transfer(beta=0.20, p=.943), nor a significant interaction between the two factors (beta=0.282, p=.398).

**Figure 2.**
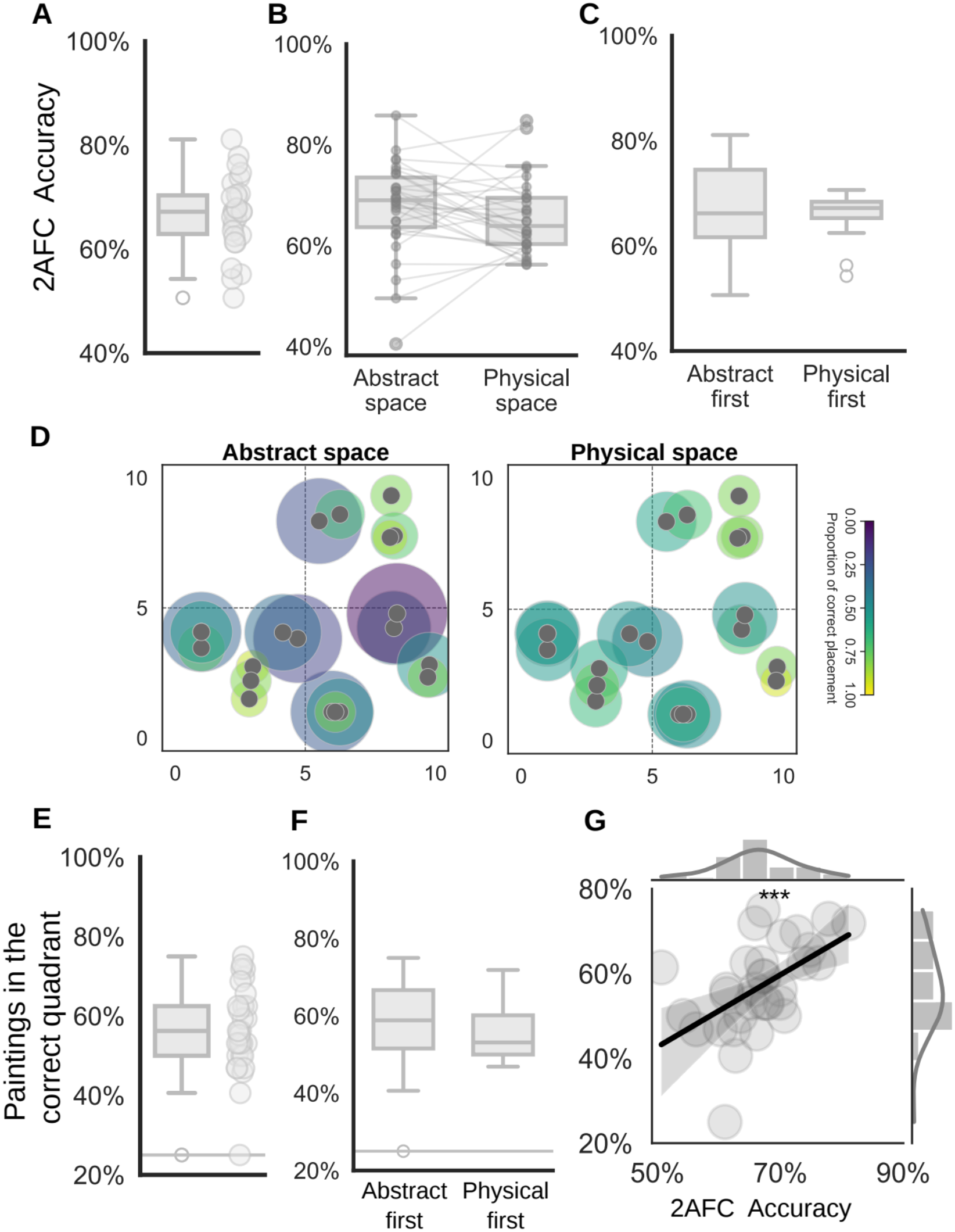
Behavioral results. **A.** Participants’ two alternative forced-choice(2AFC) mean accuracy during the fMRI. **B.** Participants’ 2AFC accuracy separately for the abstract and physical spaces. Lines connect each participant’s mean accuracy in the two spaces. There was no significant difference in accuracy between physical and abstract spaces. **C.** Participants’ mean accuracy based on run order. There was no significant difference between participants that performed an abstract space task run first and those who performed the physical space task run first. **D.** Placement accuracy and painting locations. Each panel shows original 2D positions of paintings in abstract(left) and physical(right) spaces. The radius and color gradient of each stimulus reflects the proportion of correct quadrant placements across participants. Smaller circles indicate higher placement accuracy. Dashed lines denote quadrant boundaries. **E.** Placement accuracy on the post-fMRI drag-and-drop task. Out of 35 participants, 34 placed the paintings above chance level(solid gray line). **F.** Participants’ mean accuracy in the drag-and-drop task based on run order, where there was no significant difference between participants that performed the task in the abstract space first or not. **G.** Correlation between 2AFC accuracy and drag-and-drop accuracy. Each dot represents a participant. ***= p<.001. In all panels, each dot represents a participant’s mean value and error bars represent ± standard error of the mean(SEM).

To corroborate behavioral performance and the lack of scaffolding effects across tasks in an additional sample, we ran an abbreviated online version of our paradigm with a larger sample(n=76) that contained one abstract and spatial task run. Results were consistent with behavioral findings in the fMRI experiment. Participants demonstrated comparable choice accuracy(mean= 66.97%, SD =0.09) and RTs(mean RT=1.97s, SD=1.29) with the fMRI participants. Similar to the fMRI experiment, there was no significant difference in choice accuracy between the abstract and spatial tasks(t(75)=1.03,p = .31). Given that we also counterbalanced run order in this sample, we observed no significant performance difference by task order(t(74)=1.13, p=.26). Further corroborating our results, choice accuracy was positively correlated with drag-and-drop quadrant placement accuracy(Spearman’s rho =.42, p< .001). Placement accuracy didn’t differ between abstract and physical spaces(t(75)=0.36, p=.72). Finally, we replicated the null effects of the mixed-effects regression for identity(beta=0.380, p =.131) and coordinate transfer(beta =−0.090, p =.700) on placement accuracy(Supplementary Figure 3).

### fMRI results

In the fMRI data, we focused analyses on cue trials, where the visual input was the same between the two tasks and could be related to latent variables comprising our four transfer conditions of interest(see Fig 1B). We first characterize which brain regions, namely the hippocampus or mPFC, represent the relative distance of paintings to each other in the respective abstract and physical task spaces. We then determine whether regions track these relative distances similarly in abstract and spatial tasks, while also checking if those regions exhibited scaffolding effects(i.e., run order influencing results). Notably, the place cell population code is random[45, 46] and uniformly distributed[47, 48], making it impractical to specifically classify stimuli’s 2D coordinates with fMRI[49]. Therefore, we confirm transfer of relative stimuli position in both spaces by determining which brain regions reflected generalized stimulus positions independent of stimulus identity. To add more specificity, we then classify which brain regions selectively signalled paintings’ that conserved stimuli position coordinates across spaces versus ones that changed stimuli position coordinates. Finally, we then compare the aforementioned analyses with how the hippocampus and mPFC, among other brain regions, during cue trials distinguish spatial versus abstract task contexts, independent of transfer variables(i.e., the four conditions of interest). This let us determine which task context representations better characterize the response in each region, while ignoring knowledge transfer-related variables.

### Neural representations of relative distances in spatial and abstract tasks

To investigate whether the hippocampus and mPFC represent the relative distances of stimuli within the 2D task spaces, we performed multiple regression representational similarity analysis(RSA, n=35) within each region of interest(ROI), quantifying the unique contributions of each paintings’ relative Euclidean distance between their coordinates and the other paintings, a polar location model, and a visual similarity nuisance control regressor to neural representational geometry. The Euclidean distance model was computed as the pairwise Euclidean distance between stimuli based on their 2D coordinates in each respective task space. In contrast, the polar location model was constructed by representing each painting in polar coordinates relative to the center of each space’s layout, using normalized radial distance together with the cosine and sine of angular position, and computing pairwise distances between these features vectors. Critically, the Euclidean distance and polar location models capture different properties of relative distances in the two spaces: the Euclidean distance RDM only reflects pairwise distances between paintings, thereby ignoring the global location within a respective space. Conversely, the location RDM incorporates each paintings’ position in the global geometry of the spaces, embedding them within a shared global reference frame of the full 2D layout. Finally, the visual similarity nuisance model was derived from cosine distances between PCA components (total variance explained= 80%) of image embeddings of the paintings(all visual similarity nuisance regressor results listed in Supplementary Fig. 6). Importantly, variance inflation factors (VIF) were 3.55 for ED,3.62 for polar location, and 1.02 for visual similarity.

Regression coefficients were averaged across runs within-participants and tested against zero with a two-sided one-sample t-test. In the hippocampus ROI, there was a significant effect for the location model(t(34)=-12.05, p<.001), indicating a strong relationship between neural similarity structure and the global geometry of the 2D environment. The Euclidean distance model also significantly predicted representational similarity(t(34)=6.72, p<.001), demonstrating sensitivity to pairwise distance between paintings (Fig. 3B). Critically, however, the effects of both the Euclidean distance and location models were obtained while controlling for perceptual similarity, confirming that hippocampal distance and location representations reflect relative distance information in both spaces. In the mPFC, the Euclidean distance model predicted neural dissimilarity(t(34) = 7.88, p< .001), showing that paintings far from each other are also represented dissimilarly in either space. Furthermore, the location model also exhibited a significant effect in mPFC(t(34) = −10.97, p < .001), highlighting how paintings occupying different portions of each space are also represented differently(Fig. 3B).

**Figure 3.**
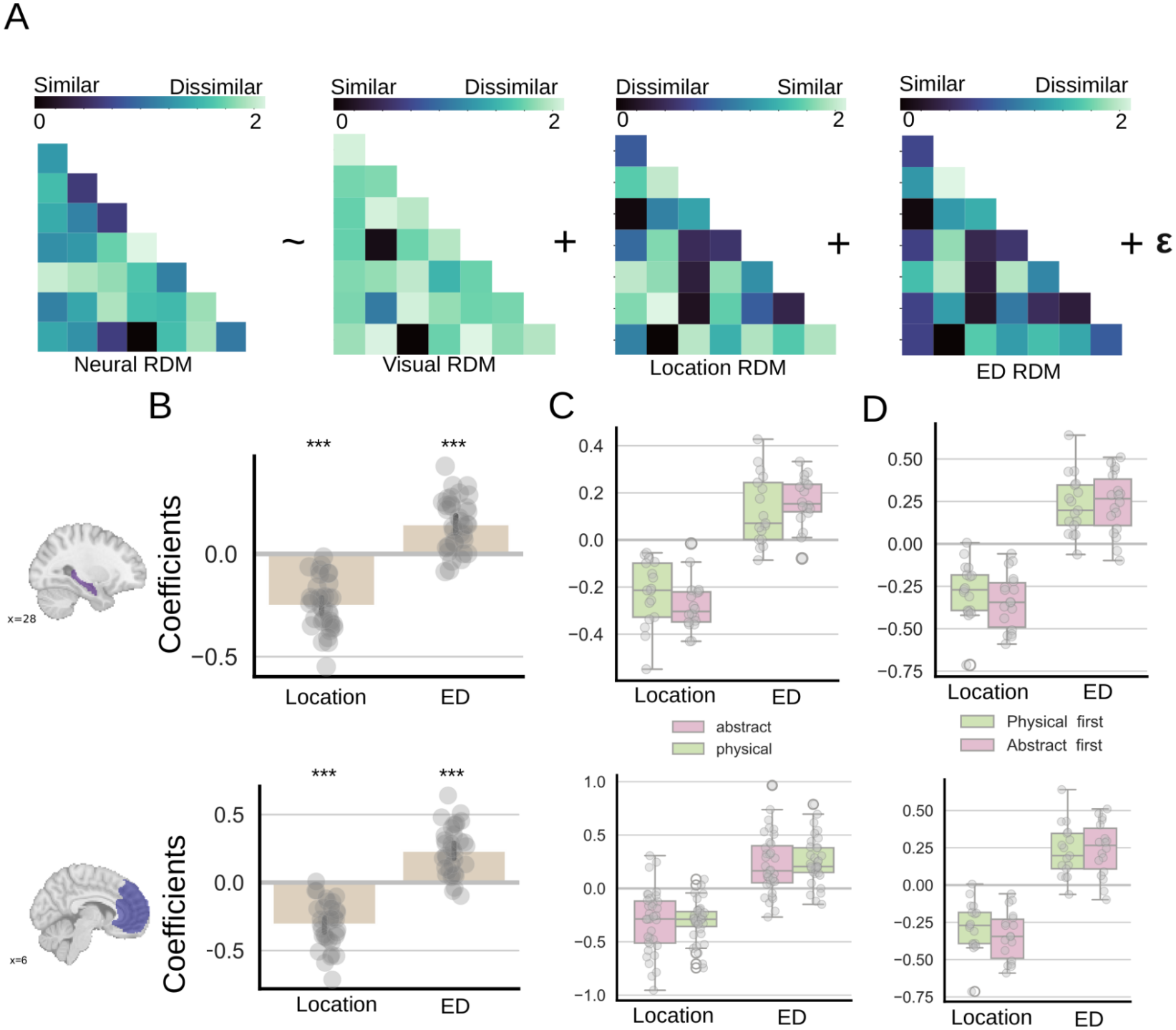
Hippocampal and medial prefrontal cortex(mPFC) representations of relative Euclidean distances in abstract and physical spaces. **A.** Schematic of the GLM used to explain neural representational geometry. Neural representational dissimilarity matrices(RDMs) from each ROI were modeled as a linear combination of Visual RDM, Euclidean Distance (ED) RDM, and Location RDM, allowing estimation of the unique contribution of each predictor. **B**. Representational similarity analysis(RSA) coefficients from hippocampus(top) and mPFC (bottom). **C**. Difference in RSA coefficients based on abstract versus physical space for hippocampus(top) and mPFC (bottom). **D**. Difference in RSA coefficients based on presentation order hippocampus(top) and mPFC(bottom). Each dot represents a participant and error bars represent ± standard error of the mean(SEM). ***= p<.001.

Testing if hippocampal map-like distance and location representations differed between abstract and physical task spaces, no significant differences were observed for polar location(t(34)=−0.28, p=.780) or Euclidean distance(t(34)=0.513, p=.611; Fig.3C, top) models. Similarly, no significant order effects(spatial-first vs. abstract-first) were detected for location (t(33)=−1.27, p=.213), or ED predictors (t(33)=0.86, p=.398; Fig.3D, top). These results suggest that hippocampal and prefrontal map-like representations of task spaces emerged equivalently for both abstract and physical spaces, Moreover, prior exposure to the physical space didn’t scaffold the formation of these representations, as no stronger effects were observed in participants who completed the physical space first.

To examine whether similar effects were present outside our ROIs, we complemented the ROI analyses with a whole-brain searchlight analysis(radius=2 voxels) with the same GLM used in the ROI-based RSA. In the Euclidean distance RSA searchlight, there were numerous regions exhibiting sensitivity to the pairwise distance between painting, most prominently in medial orbitofrontal cortex(OFC)/ventral mPFC(x=-4, y=-45, z=-5; t(34) = 5.49, p(FWE-corr)<0.001), precentral gyrus(x=-4, y=-8, z=64; t(34)=7.30, p(FWE-corr)<0.001), and right fusiform gyrus (x=37, y=-45, z=-28; t(34)=5.75, p(FWE-corr)<0.001; Supplementary Table 1). In parallel, the polar location searchlight analysis uncovered a wide range of areas, most robustly observed in right inferior frontal gyrus (x=47, y=-59, z=-31; t(34)=6.04, p(FWE-corr)<0.001), left parahippocampal cortex extending into the hippocampus(x=-25, y=-36, z=-12; t(34)=5.90, p(FWE-corr)<0.001), and left medial temporal gyrus(x=-55, y=-26, z=25; t(34)=5.95, p(FWE-corr)<0.001; Supplementary Table 2).

To corroborate our mPFC and hippocampus RSA relative distance effects, we conducted a classifier analysis to determine if representations of the abstract and physical spaces in the hippocampus and mPFC coded specific portions of both spaces along continuous geometric dimensions. The 2D abstract and physical spaces were divided into four quadrants defined by the cartesian axes of the layout, and each stimulus was labeled according to its corresponding quadrant of the space. The classifier was trained to predict quadrant identity separately for each painting, with a leave-one-subject-out cross-validation procedure. Notably, this analysis yielded significant decoding accuracy in the hippocampus(mean accuracy:36%, p=.035) above the 33% chance level, but not in mPFC (mean accuracy: 33%, p=.96). Additionally, testing for differences in classification accuracy between abstract and physical spaces in the hippocampus, we ran two separate control classifiers on each space, which didn’t differ in accuracy(t(34)=0.82, p=0.42). Asking whether classification accuracy was boosted by spatial scaffolding, we compared classifier accuracy for participants who performed the spatial task first versus the abstract task first for which we observed no significant difference between the two run orders(t(33)=1.71, p=0.10; Supplementary Fig. 5).

### Neural representations of stimulus position transfer

Confirming that the hippocampus and mPFC represented map-like distances similarly in both abstract and physical spaces, we then tested if these regions signalled generalized 2D stimulus positions for paintings that maintained the same coordinates between spaces. Critically, this initial cross-domain generalization analysis included all paintings regardless of whether they retained the same identity across runs, which allowed us to isolate signals solely related to the main effect of coordinate transfer. Notably, only participants that completed all four experimental runs were included in these analyses(n=30). To capture how neural representations changed across consecutive runs, we computed voxelwise pattern changes for each painting(delta patterns; i.e., the difference between a painting’s neural pattern in one run and the consecutive run). Independent of painting identity transfer, we then tested if these delta patterns could distinguish paintings that retained familiar coordinates from paintings that were assigned novel position coordinates across consecutive runs. A linear support vector classifier using a leave-one-painting-out cross-validation procedure successfully discriminated familiar transfer coordinates versus novel coordinates conditions from delta patterns in both the hippocampus and mPFC. Permutation testing(1,000 label shuffles within-participants) confirmed that classification accuracy exceeded chance(50%) in both regions(hippocampus mean accuracy: 58%, p=0.006, mPFC mean accuracy: 56%, p=0.009; Fig. 4B). This signified that both regions track if a painting’s coordinates have been updated or maintained, and that this information is detectable from how their neural patterns shift across runs.

**Figure 4.**
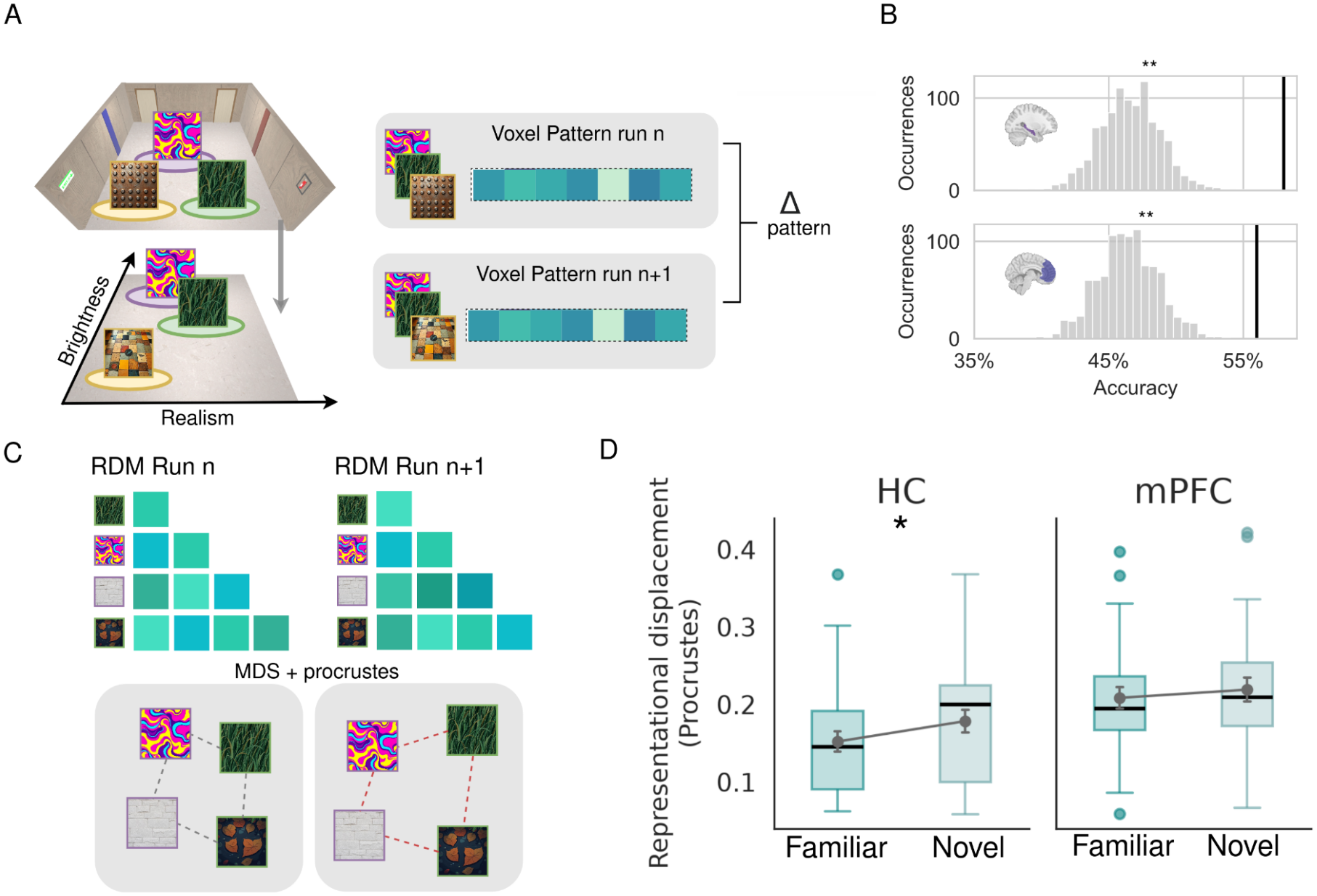
Hippocampus versus mPFC representations of stimulus position generalization across cognitive domains. **A.** fMRI voxelwise activation patterns from consecutive runs(run n and run n+1) were subtracted to yield a delta pattern capturing representational change in stimulus position coordinates, independent of stimulus identity changes across runs(stimulus coordinate conservation across runs vs. stimulus coordinate changes across runs). **B.** Significant delta patterns in the hippocampus(top) and mPFC(bottom) ROIs for real accuracy and null distribution of familiar versus novel stimulus position coordinate conditions. Vertical lines indicate observed classification accuracy. **C.** Representational dissimilarity matrices (RDMs) for stimuli with the same identity in consecutive runs(top) and their corresponding 2D multidimensional scaling(MDS) embeddings(bottom). MDS spaces from run n and run n+1 were aligned using Procrustes analysis to enable direct comparison of representational geometry across runs. **D.** Representational displacement in the hippocampus and mPFC for stimuli that maintain(familiar) or change(novel) position coordinates across domains, averaged across transfer direction(abstract to spatial and spatial to abstract). Boxes show median as a black line. Error bars show the mean ± SE across participants (N = 30).

Having established that both regions signal whether stimulus coordinates change or not, we then asked if the hippocampus and mPFC preserved a generalized representation of stimulus position for paintings that carry their coordinates from one space to another, as opposed to a more complex interaction between stimulus position/coordinate and identity transfer. In other words, we focused on the paintings that didn’t change identity to investigate if familiar coordinates are encoded in a consistent representational geometry across spaces, rather than simply detecting that a coordinate, along with a potential identity, change has occurred. To capture the structure of neural representations in each region, we projected run-wise RDMs into a 2D space through multidimensional scaling(MDS) and used Procrustes alignment to compare the geometry of consecutive runs(Fig. 4C). These embeddings reliably captured the underlying representational geometry: they showed low distortion (Kruskal’s stress-1, hippocampus: 0.13 ± 0.01; mPFC: 0.12 ± 0.01), preserved the original pairwise distances (Spearman r = 0.81 in the hippocampus and 0.79 in mPFC), and yielded virtually identical Procrustes displacements across 50 random initializations (mean seed-to-seed r ≈ 1.00; see Supplementary Fig. 7). We restricted this analysis to paintings that kept the same identity across runs. Because these paintings provided identical perceptual input in both spaces, any change in their representations could be attributed to stimulus position transfer rather than to visual similarity.

If the hippocampus and mPFC transfer a generalized code for relative stimulus position, a painting that keeps its coordinates should occupy a similar location in the representational geometry across spaces, whereas a painting assigned new coordinates should shift. To test this, we quantified representational displacement for each painting as the Euclidean distance between its aligned positions in consecutive runs, separately for paintings that retained familiar coordinates (familiar) and those assigned new ones (novel). A 2 × 2 repeated-measures ANOVA with ROI (mPFC, hippocampus) and Coordinates (familiar, novel) as within-subject factors showed higher displacement in mPFC than in hippocampus (F(1,29) = 9.11, p = .005, ηp² = .24) and, across both regions, greater displacement for paintings assigned novel coordinates than for those retaining their original coordinates (F(1,29) = 7.55, p = .010, ηp² = .21; Fig. 4D). The ROI × Coordinates interaction was not significant (F(1,29) = 2.12, p = .156, ηp² = .07). Thus, in both regions, updating a painting’s coordinates was accompanied by a reorganization of the representational geometry, while familiar coordinates remained stably encoded. This effect did not differ reliably between regions.

We next ran an exploratory analysis to test whether this transfer depended on the order in which the spaces were learned (scaffolding effects). Adding direction of transfer (abstract→physical, physical→abstract) as a third factor revealed a significant ROI × Coordinates × Direction interaction (F(1,29) = 12.91, p = .001, ηp² = .31). However, follow-up tests within each region showed no Coordinates × Direction effect in the hippocampus (F(1,29) = 0.02, p = .879, p_Bonf = 1.00) or mPFC (F(1,29) = 0.09, p = .767, p_Bonf = 1.00). This indicates we found no evidence that the order of learning shaped the transfer of map-like representations in either region. As a control analysis, we further tested whether pattern dynamics contained information in the hippocampus about identity transfer independent of coordinate condition, by classifying if paintings retained or changed identity across runs. We ran a classifier on all paintings, aiming at decoding whether paintings retained their identity across runs. This analysis didn’t classify any identity changes above chance in the hippocampus(p=.43), suggesting that the hippocampal generalized stimulus position effects were primarily driven by coordinate-related updating, rather than a more complex correlate of identity and coordinate transfer.

### Distinguishing task context representations

Finally, we asked how the mPFC, hippocampus, and other brain regions distinguished between spatial and abstract task contexts regardless of transfer condition type. Ignoring identity and coordinate transfer in these analyses allowed us to test if regions distinguish spatial versus abstract task contexts. More specifically, we conducted a whole-brain searchlight classification analysis to determine whether multivariate patterns during cue trials distinguished physical versus abstract task contexts. Classifier performance was determined using a leave-one-subject-out cross-validation procedure. At the group-level, whole-brain accuracy maps revealed above chance decoding in the hippocampus, mPFC, precuneus and superior parietal lobule(left hippocampus(x=-32, y=-38, z=-5; t(34)= 5.48, small-volume corrected(SVC) peak p(FWE-corr)<0.001; Fig.5), mPFC(x=0, y=57, z=2; t(34)= 6.01, p(SVC peak voxel FWE-corr)<0.001; Fig.5B, top and middle), left SPL (-36, -75, -36; t(34)=6.63, peak p(peak voxel FWE-corr) < 0.001; Fig. 5), and left precuneus(-13, -59, 13; t(34)=5.97, p(peak voxel FWE-corr)<0.001, Fig. 5).

**Figure 5.**
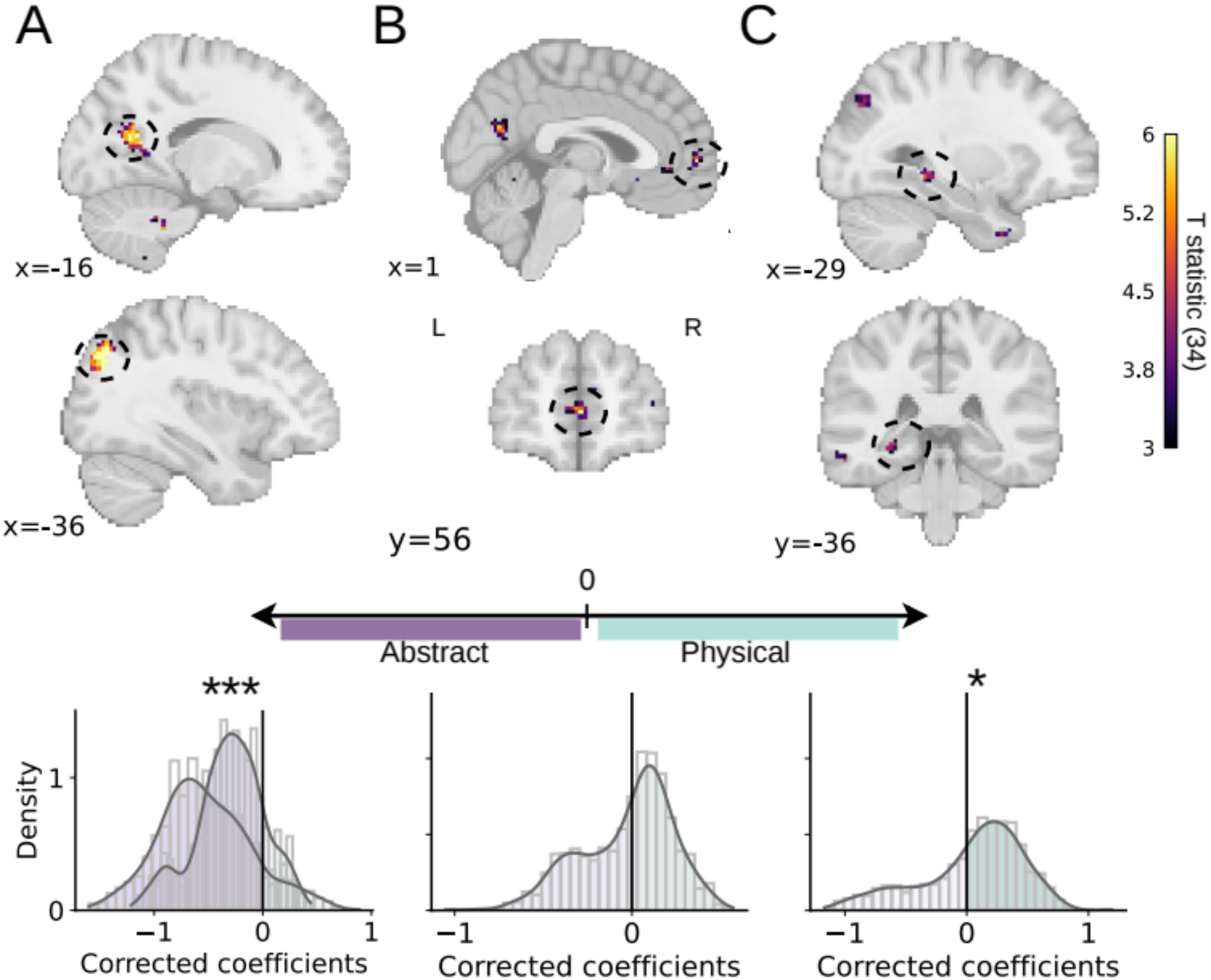
Neural representation of task contexts. **A.** Sagittal brain slices showing peak voxels from whole-brain searchlight analysis in the precuneus and superior parietal lobule. The bottom histogram shows the distribution of Haufe-corrected classifier coefficients across voxels within these ROIs, averaged across participants **B.** Sagittal and coronal brain slices showing peak voxels in the mPFC. The bottom histogram shows the distribution of Haufe-corrected classifier coefficients across voxels within this ROI, averaged across participants **C.** Sagittal and coronal brain slices showing peak voxels in the hippocampus. The bottom histogram shows the distribution of Haufe-corrected classifier coefficients across voxels within this ROI, averaged across participants. Negative coefficients indicate preferential activation for the abstract space; positive coefficients indicate preferential activation for the physical space. Histograms show distributions of Haufe-corrected classifier coefficients across voxels within 5 mm-radius spherical ROIs centred on significant peak voxels. Dashed circles indicate the location of significant peak voxels (5 mm radius shown for visualization only; not cluster extent). Brain images are displayed at an uncorrected threshold of *p* < .001 for visualization purposes. ***= p<.001, *= p<.05.

To identify which voxels were driving task discrimination and whether their contributions reflected a systematic preference for one task context over the other, we examined Haufe-corrected classifier coefficients in a post-hoc ROI analysis using 5mm sphere around the peak fMRI voxels for our significant hippocampal, mPFC, and parietal task context effects. This transformation converts classifier weights into activation patterns that more directly reflect underlying neural activation differences, allowing for interpretable characterization of voxel-wise contributions to task discrimination[50, 51]. Across all four ROIs, corrected coefficients from the classification were tested against zero and corrected for multiple comparisons using family-wise error correction(FWE; α=0.05). This analysis revealed a substantial number of voxels exhibiting reliable task-related preferences in each region(hippocampus: 42 voxels; mPFC: 41 voxels; precuneus: 46 voxels; SPL: 37 voxels), demonstrating that classification performance was supported by stable and spatially distributed representational structure within each ROI. To assess if these effects were significant above chance, we compared the observed number of significant voxels against null distributions generated via permutation testing(100 label shuffles). In all regions, the observed counts far exceeded those expected under the null(all p<0.001). We then determined which task better characterizes the differentiation in each region. We accomplished this by asking whether voxel-wise representations exhibited systematic biases towards either abstract or physical task contexts. This was investigated by analyzing the sign of significant corrected coefficients and testing deviations from a uniform distribution using binomial test. The hippocampus exhibited a subtle skew in coefficient sign (observed proportion=0.67, *p*=0.044; Fig. 5C, bottom), indicating a dominant representation of the physical over the abstract task context. No similar significant pattern was observed in the mPFC (observed proportion=0.61,*p*=0.211; Fig. 5B, bottom), suggesting more balanced conjunctive task context representation. In contrast, parietal regions exhibited consistent biases towards the abstract task context in both the precuneus and the SPL(precuneus, observed proportion =0.91, p<0.001; SPL, observed proportion =0.76, *p*<0.001; Fig. 5A, bottom).

## Discussion

Our data highlight the importance of the human hippocampus and mPFC in the transfer of map-like knowledge representations between spatial and abstract domains. We further show that the hippocampus represents conserved painting stimulus positions that transfer between physical and abstract spaces(Fig. 4). In parallel, mPFC reflects important task elements like signalling changes in task context, relational structure, and if a stimulus position or identity between spaces is novel(Figs. 3-5). In what follows, we elaborate on the precise role of hippocampal-medial prefrontal regions in using cognitive maps to flexibly transfer spatial and non-spatial knowledge representations across domains.

Relating our data to knowledge transfer between spatial and non-spatial domains in humans, we observe that the conserved relative position of paintings is signalled by the hippocampus. Finding generalized cross-domain position representations in the human hippocampus meshes with theoretical models of the hippocampal formation as a sequence generator [52, 37]. This theory posits that the hippocampus is important for representing learned sequence position in a domain general manner, which is supported by the observation of pre-assigned neural codes to specific abstract cognitive variables[45–48]. Our data takes this account one step further by suggesting that abstracted position codes in the human hippocampus support map-like knowledge transfer between non-spatial and spatial cognitive domains.

The results showing generalized position representation in the human hippocampus builds on prior work in rodents showing that hippocampal place cells also fire to specific sound frequencies in an abstract auditory space[9]. Previous research in humans demonstrated that the hippocampus, entorhinal cortex, and mPFC mapped locations and Euclidean distances in abstract knowledge spaces in a similar manner to how they tracked those variables during spatial navigation[7, 10–12, 53]. However, both behavioral and neural evidence of flexible transfer of map-like representations between spatial and abstract tasks within the same participants was missing. We advance this previous map-like abstract knowledge representation work by showing that when participants perform the spatial and abstract tasks equally well, the mPFC and hippocampus map the relative Euclidean distance between paintings in both spaces similarly. Our results point towards the hippocampus transferring position-specific codes[9], while mPFC generalizes task structure[18], across spatial and non-spatial domains, although further work is needed to corroborate this claim.

In contrast with work in rodents[18], recent work in mapping compositionality and generalization of abstract knowledge in humans has found that the mPFC/OFC and hippocampal formation don’t play clearly distinguishable roles[54–56, 22]. Notably, we recently observed separable roles for the mPFC and hippocampus in relational abstract knowledge acquisition[57]. In this prior study from our laboratory, the mPFC reflected general learning of abstract knowledge, while the hippocampus was sensitive to changing extreme coordinates(i.e., boundaries) in a cognitive map of abstract knowledge. Here, we show that the mPFC signals multiple task-relevant changes like if a painting switches its relative position during tasks as well if the task context switches. These findings are in line with previous work in rodents[58], as well as previous accounts of the mPFC/OFC as a region that reduces the dimensionality of task-relevant information to act as a pointer towards hippocampal knowledge[43, 44]. One caveat to our findings is that we don’t distinguish between OFC areas related to latent task structure representation[44, 59, 60] and more dorsal portions of rostral mPFC related to internal strategy shifts[60], which could play different roles in knowledge transfer.

Focusing on how different regions signalled changes between abstract and spatial task contexts, we observed that posteriomedial parietal regions task context change signals were driven by deviation from the abstract task context, while the hippocampus was primarily by the deviation from the spatial task context. These parietal effects follow previous work highlighting its role in integrating different magnitudes among entities in abstract knowledge spaces[62, 63; please see 64 for review]. In contrast with the hippocampus and parietal regions, mPFC task change signals were equally sensitive to abstract and spatial task contexts. These observations portend a role in conjunctive coding of task-relevant variables aligned with its putative capacity to code latent task representations[44]. Following the hippocampus’ role in generalized representation of 2D stimulus position in both spaces, we also find that hippocampus task context-changes were driven by its sensitivity to encoding spatial contexts which follows its well-established role in spatial memory(please see [4] for a review). Why would the hippocampus generalize map-like knowledge across cognitive domains and also preferentially represent spatial task contexts? Unlike the latent hippocampal coding of map-like knowledge across both tasks, it’s likely that only the spatial learning cover task requires hippocampal-dependent memory encoding of an individual painting. Consequently, we observe distinct hippocampal signals for latent map-like knowledge retention across cognitive domains and spatial memory encoding.

Building on its role in making indirect relational inferences[65, 66], our findings highlight a potential role of hippocampal cognitive maps in knowledge transfer across everyday cognitive domains. An open question is when are generalized computations needed for task transfer over orthogonalized task representations[67]. Notably, this question parallels the variable needs for hippocampal pattern completion versus separation to make episodic memory-guided decisions[68]. In either case, it’s becoming increasingly clear that only together can these distinct hippocampal computations optimize inferences.

We investigate the implicit transfer of map-like knowledge representations between cognitive maps in spatial and abstract domains, but we don’t know whether the hippocampus and mPFC perform similar computations when transmitting map-like knowledge to other individuals[69, 70]. Future work can explore how generalized computations might be optimized to teach information to others similar to curriculum learning, which entails using different training regimes to facilitate learning in organisms or machines[71]. Subsequent work can then determine if knowledge acquisition could be optimized based on individual pre-assigned map-like knowledge representations and allow it to be more effectively transferred between tasks and/or individuals[69, 72].

Inspired by the transfer of spatial-modulated hippocampal codes to non-spatial domains in rodents[9], our data show that human relational knowledge can be flexibly extrapolated across abstract and spatial cognitive maps. Using neuroimaging and behavioral tasks, we find evidence suggesting flexible transfer of map-like knowledge representations in humans is supported by generalized hippocampal position and mPFC latent task representations. Our results therefore highlight how spatial neural codes in the hippocampus can be repurposed to extrapolate knowledge across cognitive domains to make novel inferences.

## Materials and Methods

### Participants

#### fMRI study

Forty-five participants(mean age = 26.8 years, SD = 5.52; 24 self-reported females) were recruited through an online questionnaire on Qualtrics(Provo, UT, USA, https://www.qualtrics.com). Participants were remunerated and provided informed written consent to participate in the experiment. The study was approved by the local research ethics committee at Universitat Jaume I(ethics reference: CD/10/2022) and was conducted in accordance with the Declaration of Helsinki protocols. All participants were right-handed, had normal or corrected-to-normal vision, and had no history of neurological or psychiatric disorders. Two pilot participants were excluded from analyses. Of the forty-three remaining participants, eight were excluded from behavioral and fMRI analyses due to excessive movement in the scanner, poor behavioral performance(task accuracy below 56%), and/or technical difficulties during image acquisition, leaving a total of thirty-five participants. All thirty-five participants were included in the representational similarity analyses(RSAs) of Euclidean distances/polar locations(Fig. 3) and task contexts(Fig. 5). However for multivariate fMRI analyses of stimulus position transfer across spaces, participants that didn’t complete all four experimental runs in the scanner were excluded, leaving a final sample of thirty participants for those analyses(Fig. 4).

#### Online behavioral study

To corroborate our fMRI behavioral effects, data were collected from one hundred participants recruited via Prolific (https://www.prolific.com). Participants were remunerated and provided informed written consent to participate in the experiment. The study was approved by the local research ethics committee at Universitat Jaume I(ethics reference: CD/10/2022) and was conducted in accordance with the Declaration of Helsinki protocols. Participants with poor performance(task accuracy below 56%) were excluded, which yielded a total of seventy six eligible participants(mean age=33.3 years, SD = 6.5; 40 self-reported females, 30 self-reported males, and 6 self-reported as other) that were equally split between ones that completed the abstract versus spatial task run first.

#### Stimuli & Rating Validation Survey Participants

To validate the brightness and realism ratings of the painting stimuli, we recruited volunteers to complete a questionnaire asking an independent pool of participants(n=81) to evaluate realism and brightness of each painting. Online participants were remunerated and gave informed written consent before taking part in the painting validation. The validation study was approved by the local research ethics committee at Universitat Jaume I(ethics reference: CD/10/2022) and was conducted in accordance with the Declaration of Helsinki protocols. We generated one hundred and twenty paintings for the purposes of this study using an AI platform(https://deepai.org/), in accordance with the platform’s terms of service, which permit users to use, reproduce, and distribute generated images. All images exclusively depicted natural elements, with no inclusion of human figures. Here, participants first ranked eight different paintings for their brightness and realism separately, then went on to evaluation trials. At each evaluation trial, each painting was presented individually on the left side of the screen and participants gave a brightness and a realism rating via a slider (0=minimum attribute value, dark / unrealistic; 5 = maximum attribute value, bright / realistic). Ratings were recorded on a continuous scale. Brightness and realism ratings were then mapped onto the 2D space, with realism along the x-axis and brightness along the y-axis. Only data from participants who rated all presented paintings were included. Painting coordinates within the abstract space were determined by averaging ratings across participants. We then selected a subset of twenty paintings for the main task to ensure counterbalancing of Euclidean distances of trials across our 2×2 design conditions and runs. To validate the consistency of the perceptual space with the behavior observed in the main task, we examined the correspondence between participants’ abstract drag-and-drop placement and the mean ratings obtained from the independent validation sample. We computed a ground truth RDM from the painting validation ratings, and individual RDMs based on each participant’s drag-and-drop coordinates. At the group-level, participants’ RDM correlations with the ground truth RDM were significantly greater than 0(t(34)=18.26, p<.001), indicating that the abstract space constructed from the subjective ratings reliably reflected task-relevant stimuli structure. To further confirm these findings, we then generated a null distribution of 1,000 permutations by shuffling RDM values for each participant, confirming that the observed correlations were significantly above chance(p<.001, Supplementary Fig. 2).

### 2D Abstract and Physical Spaces

To create the physical and abstract 2D spaces, we selected twenty unique paintings from the prior painting validation study. The 2D coordinates of each painting in the space were defined by the realism and brightness ratings given by the independent pool of participants. Unbeknownst to participants, the 2D physical space coordinates were aligned to the realism and brightness features of the paintings. For the physical space, we developed a 3D render of an art gallery room using Blender(https://www.blender.org/), where the paintings were placed according to their 2D coordinates. The 3D room had equal lighting conditions and was enclosed within four walls. Each wall had landmark objects to facilitate memory of the room and paintings’ location.

Paintings were located in the 2D space according to a 2×2 repeated measures factorial design, where identity and coordinate transfer was manipulated across successive runs. Therefore, each painting could belong to one of four experimental conditions: a) familiar identity, familiar coordinates; b) familiar identity, novel coordinates; c) novel identity, familiar coordinates; d) novel identity, novel coordinates. As the task was structured in four runs with eight paintings each, two paintings pertained to each condition. Therefore, from one run to the subsequent one, a) two paintings were the same and occupied the exact same location as previous run(familiar identity, familiar coordinates); b) two paintings were the same but occupied a different location than the previous run(familiar identity, novel coordinates); c) two paintings were new and occupied the exact same location as previous run(novel identity, familiar coordinates); d) two paintings were novel and occupied a novel location as the previous run(novel identity, novel coordinates). Across runs, this design allowed the systematic manipulation of identity and location while maintaining controlled exposure to all stimuli. Although participants saw a total of thirty two stimuli(eight per run), only twenty unique paintings were used, due to the repetition of paintings in the identity-transfer conditions.

#### Training

Prior to fMRI scanning, participants were trained on the fMRI task to ensure complete understanding of the experimental paradigm. At the start of the training session, participants were presented with self-paced examples of realism and brightness judgments to familiarize with the rating procedure. On each trial, participants were cued with a painting and a short perceptual description (e.g, “This painting is somewhat realistic and really bright”). They were instructed to observe the image and press the space bar when ready to proceed. At that point, two novel paintings with their respective perceptual descriptions appeared on the screen and participants had to choose which one between the two was more similar to the cued one. After eight practice trials, participants performed four runs of an abbreviated version of the 2AFC task. The first two runs comprised four paintings(instead of the eight included in the fMRI task and last two runs of training). In their first training run of physical space, participants could stop the encoding videos at any moment to better observe the room(Supplementary Figure 1). Participants received feedback on their answers on the first two runs of the training. Paintings from the last run followed the experimental factorial design, with identity and location manipulations identical to the fMRI task. These paintings were therefore transferred to the first run of the fMRI session, ensuring continuity between training and scanning.

#### fMRI experiment

Stimuli were presented on a gray background and viewed through MRI-compatible goggles. The task was implemented using the PsychoPy toolbox [73] on Python 3.9. Pictures of all paintings had the same resolution and size throughout the experiment. The fMRI task was structured in four runs with eight paintings each. Participants performed one space per session, alternating between an abstract space and physical space. Crucially, the order of the sessions was counterbalanced across participants, so that approximately half of them started with the physical space, while the other half started with the abstract space. During the fMRI task, participants viewed the same task instructions as the training at the beginning of each run and were asked to press a button when they were ready to start. They were instructed that they had to for the abstract space: evaluate realism and brightness features of a painting(abstract space; and for the physical space: remember the locations of paintings). Participants were never aware that the abstract and physical tasks were related to each other, and never saw all paintings simultaneously. The task consisted of encoding and decision phases. In the encoding phase, participants familiarized with the paintings’ perceptual attributes (abstract space) or locations (physical space) by seeing all paintings one at a time, with jittered ITIs (mean=2s). In the physical space, the location of each stimulus was encoded by seeing a video of the art gallery room from the ceiling. The duration of the video and camera movement were the same for all paintings. Each painting was presented twice in randomized order in both spaces. After encoding all paintings, participants progressed to the decision phase and performed a two-alternative-forced-choice task(2AFC). At each trial, they were cued with a painting at the center of the screen and instructed to try to either evaluate its brightness and realism attributes (abstract space), or remember its location in the art gallery room (physical space). After a jittered ITI (mean=2.5s), two paintings appeared, with one on the left and one on the right of the screen. Participants indicated which one of the two was more similar(abstract task/space) or closer (physical task/space) to the cued painting. Trials were self-paced, but timed out after 9s. During the fMRI task, participants never received feedback on their responses. The self-paced decision was made by pressing the left or right button on the four-button fMRI response box. Participants used the two leftmost buttons to indicate “left” and “right” responses with their right index and middle fingers. Additionally, left and right correct answers throughout the experiment were counterbalanced. Each run included two encoding blocks and two decision blocks with thirty-two trials. Blocks were repeated twice, thereby totaling four encoding phases and sixty-four trials per run. The Euclidean distance(ED) of decision trials was counterbalanced across conditions and spaces to ensure equal choice difficulty throughout the four experimental runs. Furthermore, cued and choice paintings were counterbalanced, so that each painting appeared twice as a cue and four times as a choice in each decision block.

#### Post-fMRI drag-and-drop task

After completing the fMRI task, participants went on to perform a surprise drag & drop task on a laptop. Here, all paintings from each space were presented separately, and participants were asked to place them according to their perception(abstract space) and memory (physical space). To avoid spatial scaffolding effects, all participants completed the drag-and-drop for the abstract space before the physical space. For the abstract space, the placement was performed within a grid with X- and Y-axes representing “Realism and Brightness” respectively, while for the physical space participants were presented with a bird’s eye view of the art gallery room.

#### Online behavioral task

Participants from the online pool first underwent a training phase analogous to the pre-fMRI training. During training, they made realism and brightness similarity judgments on eight example trials to familiarize with the task. Following the training, participants performed two short runs and two full runs of the task. Each trial in the online task had a nine-second timeout and a minimum response time of 500ms. To ensure adequate task engagement, participants who failed to respond within the 9s time limit on four consecutive trials were automatically discontinued from the task. After completing the task, participants went on to a surprise drag-and-drop task, in which all paintings from each space were presented separately. Participants were instructed to place paintings according to their perceptual attributes(abstract task space) or spatial locations(physical space), mirroring the procedure used in the fMRI study.

#### Behavioral data analysis

Only trials with durations shorter than nine seconds were included. Participants that exhibited a mean accuracy below 56% were excluded from further analysis, leaving with a total of thirty participants for behavioral data. We defined a choice distance for each trial, which was computed as the absolute difference between the 2D Euclidean distance of a cued painting from both choice paintings.

#### MRI Sequence

Whole-brain structural and functional MRI data were acquired with a 3T Siemens MAGNETOM Cima.X MRI scanner using a 20-channel head coil. Structural T1-weighted images were acquired using an MPRAGE sequence(TR = 2.3s; flip angle = 8, slice thickness = 1.2 mm). Four whole-brain functional runs were acquired using a T2*-weighted multi-band echo-planar imaging (EPI) sequences(voxel size= 2.3mm isotropic, TR = 1.7s; TEs = 20ms; flip angle=70; resolution matrix =80×80, multi-band acceleration factor = 2). Field maps were acquired using a dual-echo gradient-echo sequence (TR = 620ms; TE1 = 4.92 ms, TE2 = 7.38 ms; flip angle = 60°; voxel size = 2.3 mm isotropic; 64 slices).

#### Preprocessing

Data were processed within the fMRIPrep 23.0.2 framework[74] which is based on Nipype 1.8.6. The T1-weighted image was corrected for intensity non-uniformity (INU) with N4BiasFieldCorrection, distributed with ANTs 2.3.3, and used as T1w-reference. The T1w-reference was then skull-stripped with a Nipype implementation of the antsBrainExtraction.sh workflow (from ANTs), using OASIS30ANTs as target template. Brain tissue segmentation of cerebrospinal fluid (CSF), white-matter (WM) and gray-matter (GM) was performed on the brain-extracted T1w using FAST (FSL 6.0.5.1). Brain surfaces were reconstructed using recon-all (FreeSurfer 7.3.2), and the brain mask estimated previously was refined with a custom variation of the method to reconcile ANTs-derived and FreeSurfer-derived segmentations of the cortical gray-matter of Mindboggle. Volume-based spatial normalization to one standard space (MNI152NLin2009cAsym) was performed through nonlinear registration with antsRegistration (ANTs 2.3.3), using brain-extracted versions of both T1w reference and the T1w template. For each of the functional scanning runs the following preprocessing within the fMRIPrep 23.0.2 framework was performed. First, a reference volume and its skull-stripped version were generated using a custom methodology of fMRIPrep. fMRI runs were slice-time corrected to 0.96s (0.5 of slice acquisition range 0s-1.92s) using 3dTshift from AFNI. The blood-oxygen-level-dependent (BOLD) fMRI signal reference was then co-registered to the T1w reference using bbregister (FreeSurfer) which implements boundary-based registration. Co-registration was config.d with six degrees of freedom. Head-motion parameters with respect to the BOLD reference (transformation matrices, and six corresponding rotation and translation parameters) are estimated before any spatiotemporal filtering using mcflirt (FSL 6.0.5.1). Several confounding time-series were calculated based on the preprocessed BOLD signal: framewise displacement (FD), DVARS and three region-wise global signals. FD and DVARS are calculated for each functional run, both using their implementations in Nipype (following the definitions by [75]). The three global signals are extracted within the CSF, the WM, and the whole-brain masks. Additionally, a set of physiological regressors were extracted to allow for component-based noise correction(CompCor). Principal components are estimated after high-pass filtering the preprocessed BOLD time-series (using a discrete cosine filter with 128s cut-off) for the two CompCor variants: temporal (tCompCor) and anatomical (aCompCor). The BOLD time-series were resampled into standard space, generating a preprocessed BOLD run in MNI152NLin2009cAsym space. The exclusion criteria for excessive movement was set with a FD greater than 0.20.

#### fMRI analysis

The pre-processed BOLD time series data of each run were modeled with a general linear model (GLM) on Nilearn 0.10.1 (Python 3.9, https://nilearn.github.io/) using a boxcar function and the default canonical hemodynamic response function(HRF). In addition to task-relevant regressors, the GLM contained twelve nuisance regressors, six of which pertaining to participants’ head motion(three rotation parameters and three translation parameters) and six pertaining to anatomical physiological noise(aCompCor). No smoothing was performed. The GLM was designed to capture neural activity during time frames preceding the decision phase, corresponding to periods in which participants viewed a cued painting prior to making a choice. This analysis yielded voxelwise beta estimates associated with cue painting trials prior to making a choice.

### 2D coordinate analysis

Building on the trial-wise voxelwise beta estimates obtained from the first-level GLM, we next characterized the representational geometry of cued paintings within the hippocampus and medial prefrontal cortex (mPFC) regions of interest(ROIs) to test how these regions encode the 2D task space. For each participant and run, stimulus-specific beta maps corresponding to the cue viewing period were extracted within each ROI. Within each ROI, neural representational dissimilarity matrices (RDMs) were computed separately for each run as 1 minus the Spearman correlation between all pairs of paintings. To investigate whether neural similarity structure reflected properties of the 2D spaces beyond low-level visual similarity, we constructed run-specific model RDMs. A visual RDM was derived from image embeddings computed on grayscale versions of each painting, using the *imgbeddings* package (CLIP, patch32 variant; over 700 dimensions per image). Because the embeddings have many more dimensions than the eight paintings per run, we applied principal component analysis (PCA) to the embedding vectors, retaining the components that together explained 80% of the variance, so that the regressor reflects the main axes of visual variation across paintings and not low-variance dimensions. A visual similarity dissimilarity matrix(RDM) was computed by calculating pairwise cosine distances between the PCA-transformed embeddings. To evaluate if our results depended on dimensionality reduction, we recomputed the visual RDM from the z-scored embeddings without PCA. This RDM closely matched the PCA-based RDM in every run (Spearman ρ = 0.85–0.91; mean ρ = 0.89). A 2D Euclidean distance(ED) model captured pairwise Cartesian distance between stimuli based on their 2D coordinates in either task space. To further test for representation of the relative location of a stimulus, we implemented a polar location model in which, for each run, the geometric center of the layout of each space was computed and each stimulus was represented by its normalized radial distance from center together with the cosine and sine of its angular position (θ); pairwise Euclidean distances between these feature vectors defined the location RDM. Each RDM was defined as a 8×8 matrix, while statistical testing was carried on the lower triangle. All RDM vectors(Neural, Visual, ED, location) were z-scored prior to analysis. For each participant, run, and ROI, we performed multiple regression representational similarity analysis(RSA).

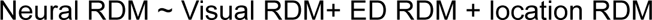

to estimate the unique variance in neural representational geometry explained by visual similarity, absolute 2D Euclidean distance, and location. Regression coefficients were averaged across runs within-participants and tested with two-tailed one-sample t-tests against zero at the group-level to determine whether hippocampus and mPFC reliably encoded the geometry of each 2D space. To corroborate the representational similarity analyses(RSAs), we performed a classifier analysis to test whether hippocampus and mPFC encoded categorical location information about 2D abstract and physical spaces. Spaces were divided into four quadrants based on the Cartesian axes defining the layout, and each stimulus was assigned to one quadrant according to its 2D coordinates. For each participant, run, and ROI, beta estimates of each painting from the cue period served as input for a classifier trained to decode quadrant identity. We applied a leave-one-participant-out cross-validation procedure. Decoding accuracy was averaged across cross-validation folds and tested against chance after one thousand permutations. To investigate differences in classification accuracy between physical and abstract spaces, we ran two separate classifiers for each space and compared their accuracies with a repeated samples t-test. Investigating the presence of scaffolding effects, we compared quadrant classification accuracy between participants that performed the physical task space first and participants who performed the abstract task space first with an independent samples t-test. Furthermore, testing the presence of these effects across the brain, we conducted a whole-brain searchlight analysis. For each searchlight sphere(radius = 2 voxels) we applied the GLM used in the ROI based RSA analysis.

### Stimulus position representational transfer analyses

To test if changes in the 2D coordinates assigned to paintings modulated their neural representations, we first quantified within-stimulus representational change across consecutive runs, independent of whether the painting stimuli maintained the same identity across the run pairing(abstract-physical or physical-abstract). This analysis was carried out including participants that had four fully completed experimental runs, where only thirty participants were analyzed. For each consecutive run pairing, we computed delta patterns of each painting by subtracting their voxelwise activation pattern in run n+1 from its corresponding pattern in run n. This yielded a delta vector capturing representational change across runs for each painting. We then tested whether these delta patterns carried information about changes in coordinates, independent of stimulus identity, by training a linear support vector classifier to discriminate paintings according to their coordinate novelty condition(familiar vs novel stimulus coordinates), independent of whether the painting maintained the same identity between the run pairing, using a leave-one-painting-out cross validation procedure. Statistical significance was assessed by permutation testing(1,000 permutations) in which we randomly shuffled coordinate novelty condition labels within participants.

Subsequently, we focused on painting stimuli that didn’t change identity between runs, comparing run pairings where stimulus coordinates were conserved between runs versus ones where stimulus coordinates changed(whether coordinate changes reshaped the configuration of neural representations). We performed a representational geometry analysis using multidimensional scaling (MDS) and Procrustes alignment. For each participant, ROI, and run, we used MDS to embed the representational dissimilarity matrix (RDM) into a 2D space, so that each painting was a point and the Euclidean distances between points approximated the pairwise neural dissimilarities. We then used Procrustes alignment to map the embedding of one run onto that of the consecutive run, and defined each painting’s displacement as the Euclidean distance between its aligned position across consecutive runs. We assessed the embeddings in three ways. First, we computed Kruskal’s stress-1 between the RDM distances and the embedded distances, with lower values indicating less distortion. We then investigated correspondence with the original distances by computing the Spearman correlation between the RDM distances and the embedded distances. Finally, we analyzed seed-to-seed stability: because MDS starts from a random configuration, we refit both embeddings with 50 different random seeds, computed the Procrustes displacement of each painting for every seed, and correlated (Spearman correlation) the displacement values for every pair of seeds; the average of these correlations quantifies how much the displacement depends on the random initialization. Values were averaged across run pairs for each participant. Displacement values were entered into a 2 × 2 repeated-measures ANOVA with ROI (mPFC, hippocampus) and Coordinates (familiar, novel) as within-subject factors. In an exploratory analysis, we added direction of transfer (abstract→physical, physical→abstract) as a third factor, and followed up the resulting interaction with within-ROI tests of Coordinates × Direction, Bonferroni-corrected across ROIs.

### Task context analysis

Given that the spatial and abstract tasks were very different in nature since one had an explicit mnemonic component and the other didn’t, we investigated which brain areas distinguished which task they were doing during the cue trials and what drove that distinction. To identify brain regions that differentially represented performing abstract and physical tasks when viewing the cue paintings, we conducted a whole-brain searchlight analysis(radius=4mm) using a linear support vector classifier, restricted to gray matter with a gray matter mask. This analysis tested whether neural activation patterns could reliably distinguish between abstract and spatial tasks from the cue trials. Classifier performance was evaluated using a leave-one-subject-out cross-validation procedure. The analysis was performed on beta images obtained from the multivariate GLM, specifically the beta estimates associated with all painting stimuli within a given space. To capture task context representations, beta estimates were averaged across paintings to generate a mean abstract and a mean spatial task representation for each session and participant. This yielded a classification accuracy whole-brain map for every participant, which were entered into SPM12 for second-level analyses to identify brain regions showing above-chance discrimination between abstract and physical space at the group-level. To characterize the representational content underlying classifier effects, we conducted follow-up analyses on regions identified in the searchlight results. Specifically, we extracted post-hoc 5mm-radius spherical ROIs centered on significant peak voxels in the left hippocampus, mPFC, precuneus and superior parietal lobule. Within each ROI, we examined reliability and directionality of Haufe-corrected classifier coefficients[50,51] which represent voxel-wise coefficients that reflect neural activation differences between spaces. Coefficients from the non-permuted(real) classification were tested against zero using one-sample t-tests across participants, with resulting p-values corrected for multiple comparisons using family-wise error correction(FWE; α=0.05). Voxels surviving correction for multiple comparisons were considered to show reliable task preference. To test whether the observed number of significant voxels exceeded chance expectations, we compared this count to a null distribution generated by repeating the classification with permuted class labels(100 permutations). A permutation-based p-value was computed as the proportion of permutations in which the number of surviving voxels equaled or exceeded the observed count, providing a measure of pattern reliability. Finally, to determine whether each ROI exhibited a dominant preference for the abstract or physical task, we examined the sign of the significant voxelwise coefficients and tested deviations from a 50/50 distribution of positive versus negative coefficients using a binomial test.

### Statistical Analyses/Thresholds

For whole-brain searchlight analyses, clusters were identified using a voxel-wise threshold of p < 0.001(uncorrected) and considered significant if they survived cluster-level family-wise error (FWE) correction at either the peak voxel- or cluster-level. Due to our previous hypotheses, hippocampal and mPFC whole-brain results were small-volume corrected(SVC) for multiple comparisons(p<.05) using corresponding hippocampal and mPFC ROIs.

### ROIs

The hippocampal ROI was defined based on the Automated Anatomical Labeling (AAL) atlas. For the medial prefrontal cortex, ROIs were derived from the Harvard-Oxford cortical and subcortical structural atlases. Specifically, we included the following regions: frontal pole, orbitofrontal cortex, frontal medial cortex, subcallosal cortex, paracingulate gyrus, and the anterior division of the cingulate gyrus. These regions were combined to create a comprehensive mPFC mask for subsequent analyses.

## Acknowledgements

We thank Eva Alfayate Sáez, Marta Molero Cartón, and Sara Matesanz for help with MR scheduling and scanning at the Fundación CIEN. We thank Sam Berens for helpful advice on fMRI analyses. This research is supported by grants awarded to RK from the Valencian Community’s Program for the Support of Talented Researchers (CIDEGENT/2021/027) and Spanish Science, Innovation, and University Ministry (PID2025-170414NB-I00 and CNS202-165212).

## Competing Interests

The authors declare they have no competing interests

## Notes

### Competing Interest Statement

The authors have declared no competing interest.

