## Supplementary Figures & Tables for "Transferable hippocampal map-like knowledge representations between abstract and spatial domains"

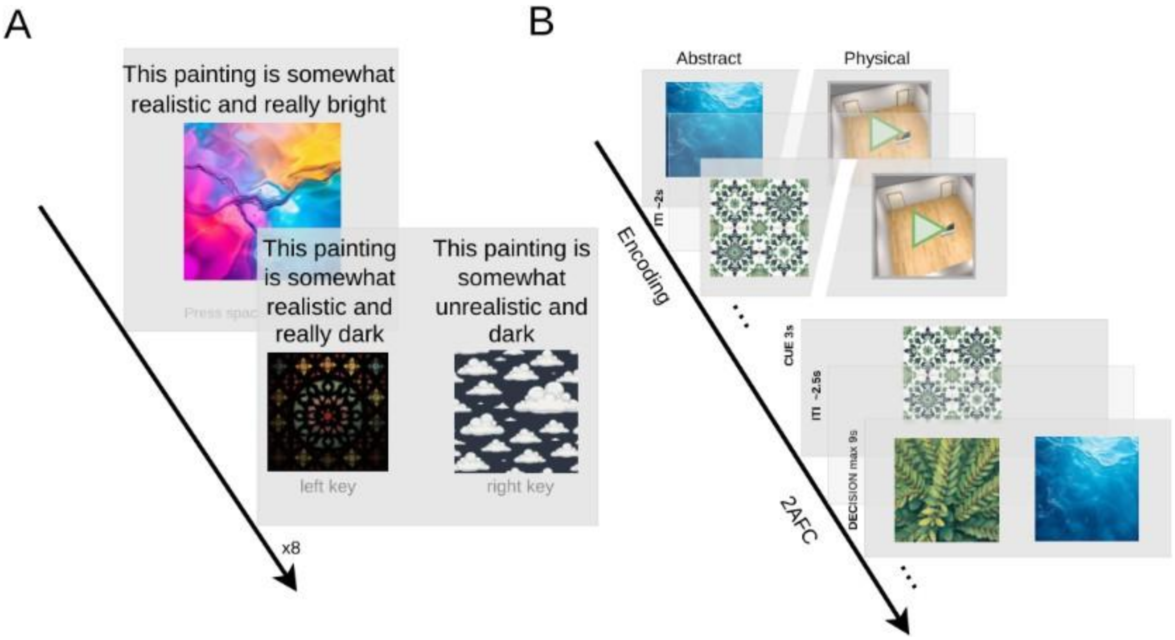


**Supplementary Figure 1, related to Figure 1. A.** Participants completed eight self-paced abstract task training trials, where they practiced evaluating the relative brightness and realism of paintings with feedback whether their choice was correct. On each trial, a single painting with explicitly written brightness and realism attributes was presented. Participants pressed the spacebar when ready to proceed to the choice. They were then presented with two additional paintings as the choice options on the left and right of the screen that were each labeled with brightness and realism attributes. Participants were instructed to select the choice option most similar in realism and brightness to the initially presented painting. For feedback, incorrect responses were followed by a repeated presentation of the options with experimenter guidance. Painting stimuli from this initial training phase weren’t reused in later training or task phases. **B**. Following initial training, participants completed four interleaved practice runs of the physical and abstract tasks. The first two runs were shortened(four paintings each), while the last two were the full amount of stimuli(eight paintings per run). Stimuli from the final training run were carried over to the first fMRI run, where training run order matched the run order used in the fMRI task.

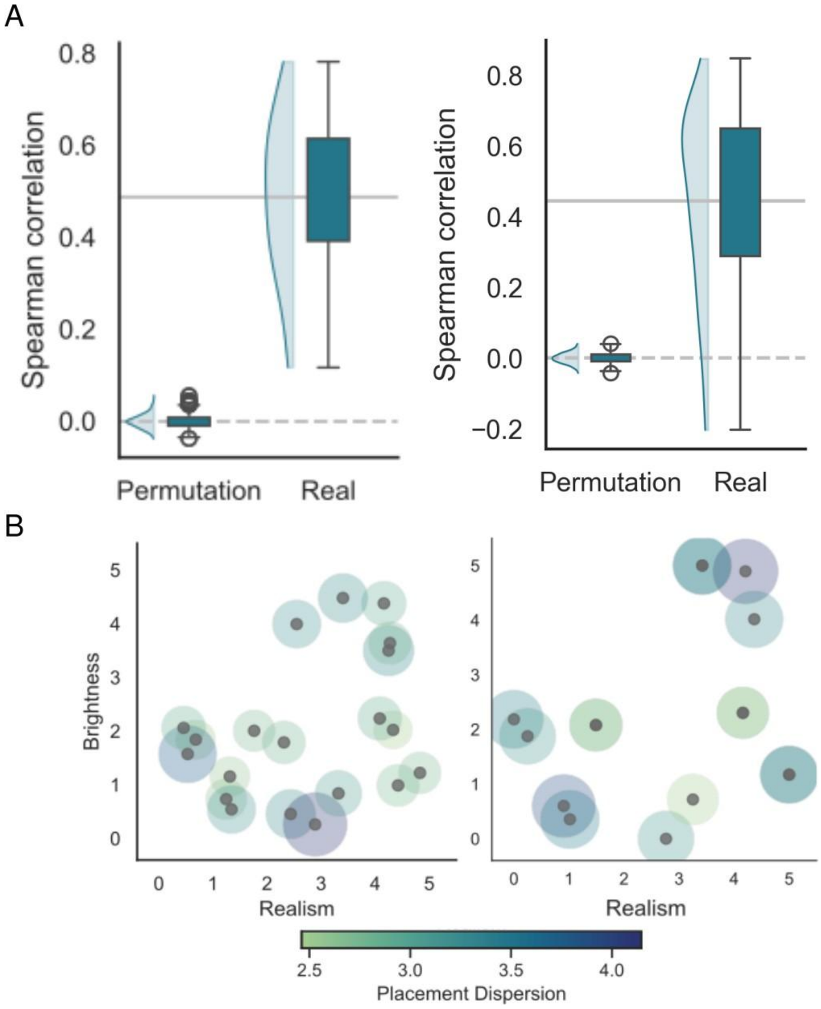


**Supplementary Figure 2, related to Figure 1.** To validate the consistency of perceptual judgments about the abstract space with drag-and-drop behavior observed in the fMRI experiment, we examined the correspondence between participants’ abstract drag-and-drop placement($n=35$) and the mean subjective ratings obtained from the independent validation sample($n=81$). We computed a ground truth representational dissimilarity matrix(RDM) from the painting validation ratings and individual RDMs based on each participant’s drag-and-drop coordinates. **A.** Participants’ RDM correlations with the ground truth RDM were significantly greater than zero for both fMRI($t(34)=18.3$, $p<.001$; left) and online tasks ($t(80)=10.4$, $p<.001$; right), while also significantly above chance after 1000 permutations (both $p<.001$). **B.** Placement dispersion across paintings for the fMRI(left) and online(right) tasks. Each point represents a painting positioned at its original target coordinates within the 2D task space. Circle size and color indicate placement dispersion across participants, computed as the Euclidean combination of the standard deviations in x- and y-placement coordinates. Larger and darker circles reflect greater variability in placement estimates across participants, whereas smaller circles indicate more spatially consistent memory representations. Dashed lines denote the midpoint boundaries separating the four spatial quadrants.

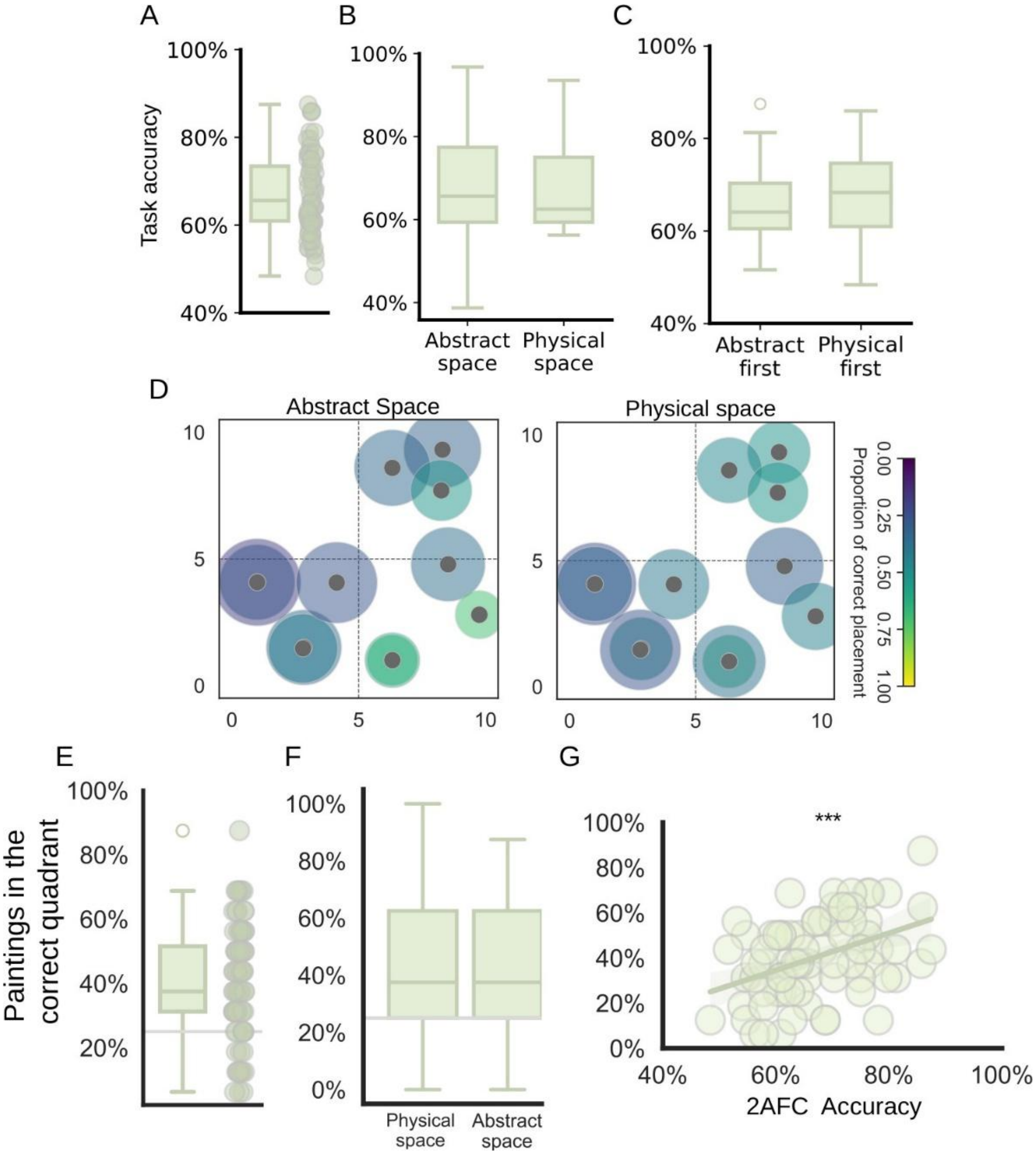


**Supplementary Figure 3, related to Figure 2.** Online behavioral experiment results(n=76).
**A.** Participants’ mean accuracy on the 2AFC task. **B.** Participants accuracy on the 2AFC for abstract and physical space. There was no significant difference in accuracy between physical and abstract spaces ($t(75)=.36$, $p=.72$). **C.** Participants mean accuracy based on run order. There was no significant difference between participants that performed abstract space first and those who performed physical space first, replicating the absence of spatial scaffolding effect on overall accuracy($t(74)=1.13$, $p=.26$). **D**. Placement accuracy and painting locations. Each panel shows original 2D positions of paintings in abstract (left) and physical (right) spaces. The radius and color gradient of each stimulus reflects the proportion of correct quadrant placements across participants. Smaller circles indicate higher placement accuracy. Dashed lines denote quadrant boundaries. **E**. Placement accuracy on the post-task drag-and-drop. Chance placement level in the correct quadrant is 33%. **F.** Participants accuracy on the drag-and-drop task for abstract and physical space. **G.** Correlation between 2AFC accuracy and drag-and-drop accuracy. Each dot represents a participant. *** indicates that 2AFC accuracy was positively correlated with mean placement accuracy in the drag-and-drop task at $p<.001$. Error bars represent ± standard error of the mean(SEM).

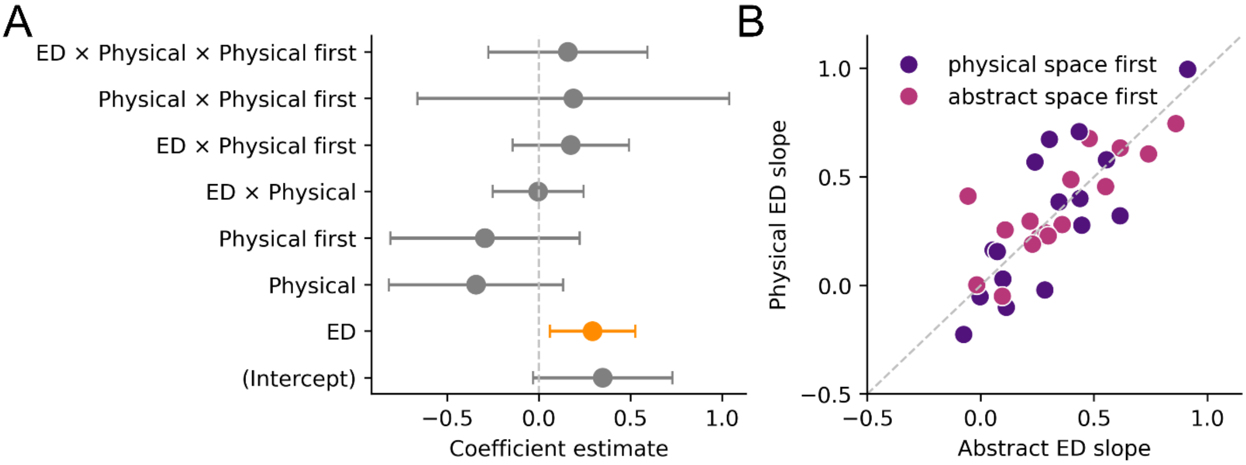


**Supplementary Figure 4, related to Figure 2. Task domain order effects on accuracy. A.** Fixed-effect coefficient estimates (points) with 95% confidence intervals (error bars) from a trial-level logistic mixed-effects model predicting accuracy from Euclidean distance (ED), task space (abstract vs. physical), run order (abstract first vs. physical first), and their interactions. Euclidean distance was the only significant predictor of accuracy (orange); neither task space, run order, nor any interaction included zero-excluding estimates (gray). The dashed vertical line indicates zero. **B.** Participant-level Euclidean distance slopes in the physical task (y-axis) plotted against those in the abstract task (x-axis). Each point represents one participant, colored by run order (purple: physical space first; pink: abstract space first). The dashed diagonal indicates equal slopes across spaces.

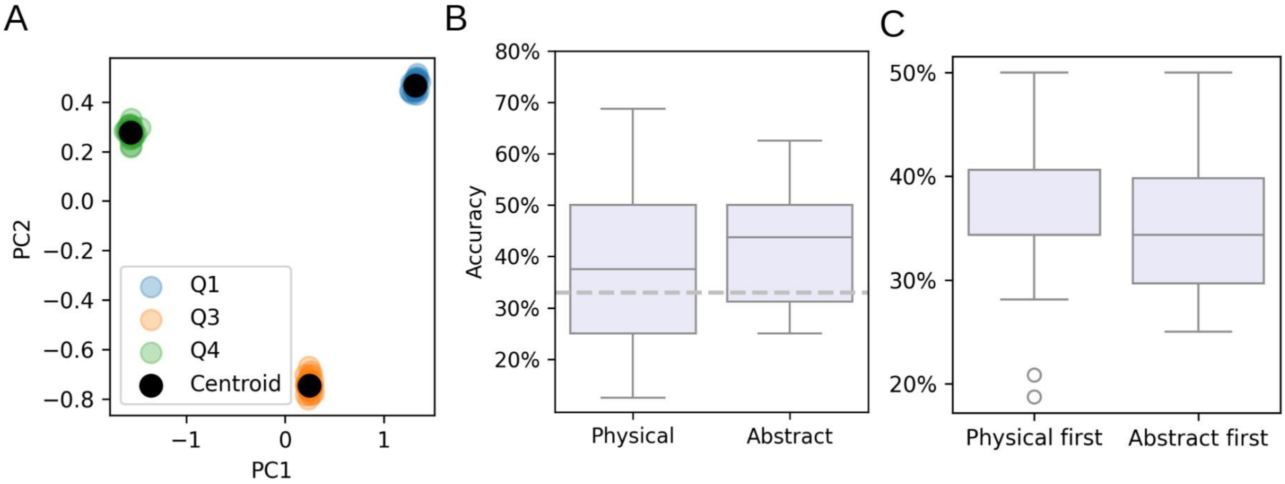


**Supplementary Figure 5, related to Figure 3**. **A.** Weights derived from the linear support vector classifier (SVC) trained to classify quadrant location (Q1–Q4) were aggregated across participants and projected into a two-dimensional(2D) representational space using PCA. Each point represents the classifier weight vector associated with a given quadrant label, projected onto the first two principal components(PC1 and PC2). Colors indicate quadrant classes, and semi-transparent points show individual weight vectors. Black markers denote class centroids computed as the mean PC1 and PC2 coordinates within each quadrant category. **B.** Testing for differences in classification accuracy between abstract and physical spaces in the hippocampus, we ran two separate control classifiers on each space, which didn’t differ in accuracy($t(34)=0.82$, $p=0.42$) **C.** We further examined whether prior exposure to spatial structure influenced decoding performance by comparing participants who completed the spatial task first versus those who completed the abstract task first. No significant difference in classification accuracy was observed between run orders($t(33) = 1.71$, $p = 0.10$).

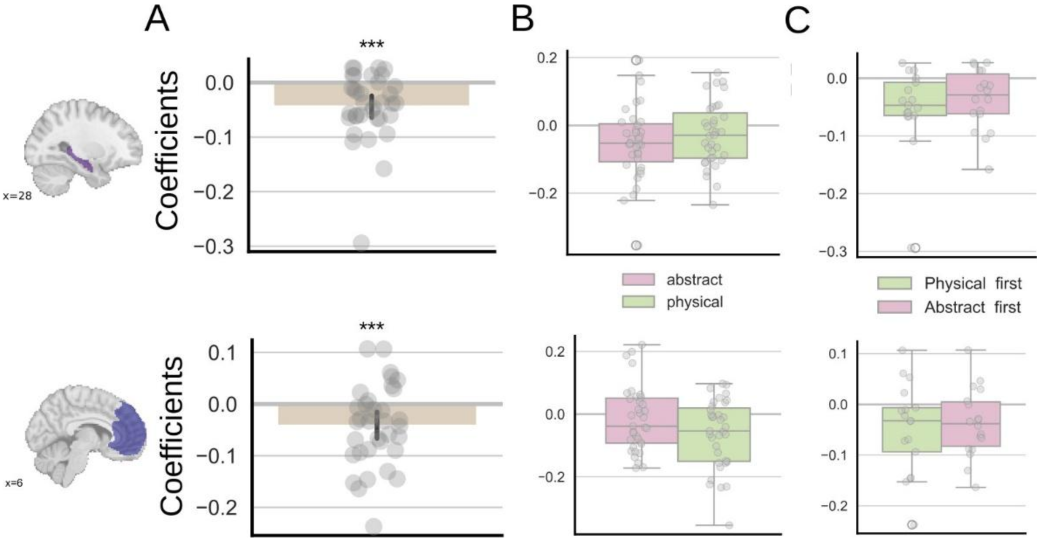


**Supplementary Figure 6, related to Figure 3.** Effects of the visual similarity nuisance regressor model on neural representational dissimilarity. **A.** In the hippocampus(top), visual similarity significantly predicted representational structure, indicating that paintings sharing perceptual features(e.g., realism and brightness) were encoded more similarly ($t(34)=-4.14$, $p=.001$). A comparable effect was observed in medial prefrontal cortex(bottom), where visual similarity also significantly accounted for neural dissimilarity patterns ($t(34)=-3.19$, $p=.003$).

**B.** Difference in RSA coefficients based on space for hippocampus (top, ($t(34)=-0.87$, $p = .389$) and mPFC (bottom, ($t(34)=1.83$, $p=.08$). **C.** Difference in RSA coefficients based on presentation order hippocampus(top, ($t(34)=0.68$, $p=.50$) and mPFC(bottom, (top, ($t(34)=0.35$, $p=.73$). Each dot represents a participant and error bars represent $\pm$ standard error of the mean(SEM). ***= $p<.001$

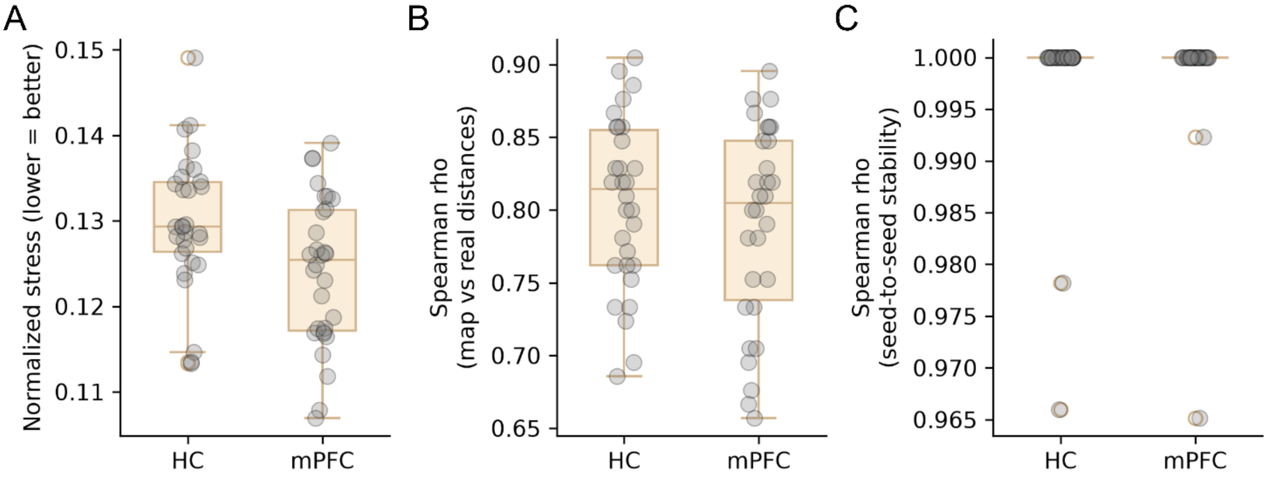


**Supplementary Figure 7, related to Figure 4. MDS embeddings of hippocampal and mPFC.** Distributions of embedding quality metrics for run-wise 2D multidimensional scaling (MDS) solutions of representational dissimilarity matrices (RDMs) in the hippocampus (HC) and medial prefrontal cortex (mPFC). Each gray point represents one participant's embedding; boxplots show the median. **A.** Normalized stress (Kruskal's stress-1), where lower values indicate less distortion between the embedded configuration and the original RDM. Stress was low in both regions (HC: $0.13 \pm 0.01$; mPFC: $0.12 \pm 0.01$). **B.** Spearman correlation between pairwise distances in the 2D MDS map and the original RDM distances, indicating that the embeddings preserved the original distance structure (HC: $\rho = 0.81$; mPFC: $\rho = 0.79$). **C.** Seed-to-seed stability, quantified as the Spearman correlation between Procrustes displacements obtained across 50 random MDS initializations. Stability was near-perfect for nearly all participants ($\rho \approx 1.00$).

| Region | p(FWE) | z score | x | y | z |
|---|---|---|---|---|---|
| Precentral gyrus | $< 0.001$ | 7.30 | -4 | -8 | 64 |
| Precuneus | 0.045 | 5.91 | -4 | -54 | 34 |
| Left lateral occipital cortex | $< 0.001$ | 5.90 | -39 | -75 | 34 |
| Right fusiform gyrus | $< 0.001$ | 5.75 | 37 | -45 | -28 |
| Orbitofrontal cortex | $< 0.001$ | 5.49 | -4 | 45 | -5 |
| Occipital cortex | $< 0.001$ | 5.47 | -9 | -82 | 9 |
| Left IPL | 0.03 | 5.43 | -50 | -68 | 41 |
| Left inferior frontal gyrus | 0.01 | 5.36 | -53 | 15 | 39 |
| Left dlPFC | 0.00 | 5.31 | -36 | 27 | 43 |
| Left SPL | $< 0.001$ | 5.27 | -27 | -70 | 39 |
| Right frontal pole | 0.01 | 5.24 | 30 | 48 | 34 |
| Left lingual gyrus | 0.04 | 5.16 | -13 | -56 | 2 |
| Left precentral gyrus | 0.00 | 5.15 | -36 | -1 | 53 |
| Posterior cingulate cortex | $< 0.001$ | 5.07 | -4 | -54 | 23 |
| Right occipital cortex | $< 0.001$ | 5.05 | 30 | -86 | 32 |
| Right angular gyrus | $< 0.001$ | 5.05 | 44 | -68 | 27 |
| Right occipital cortex | $< 0.001$ | 5.03 | 14 | -82 | 11 |
| Right frontal pole | $< 0.001$ | 4.97 | 37 | 48 | 7 |
| Left TPJ | 0.01 | 4.94 | -64 | -40 | 25 |
| Left insula | 0.04 | 4.90 | -34 | 8 | 9 |
| Right IPL | $< 0.001$ | 4.83 | 40 | -42 | 41 |
| Left mPFC | 0.04 | 4.81 | -18 | 52 | 34 |
| Right insula | 0.04 | 4.63 | 44 | -6 | -14 |
| Right supramarginal gyrus | 0.01 | 4.61 | 56 | -45 | 25 |
| Right dlPFC | $< 0.001$ | 4.53 | 49 | 24 | 32 |
| Right inferior frontal gyrus | $< 0.001$ | 4.47 | 44 | 4 | 34 |
| Right SPL | 0.01 | 4.39 | 24 | -68 | 43 |

**Supplementary Table 1**, **related to Figure 3.** RSA searchlight Euclidean distance effects

| **Region** | **p(FWE)** | **z score** | **x** | **y** | **z** |
|---|---|---|---|---|---|
| Right IFG | 0.000 | 6.04 | 47 | -59 | 41 |
| Left parahippocampus/hippocampus | 0.000 | 5.90 | -25 | -38 | -12 |
| Left IFG | 0.000 | 5.50 | -50 | -56 | -37 |
| Right cuneus | 0.011 | 5.14 | 19 | -66 | 7 |
| Left medial temporal gyrus | $< 0.001$ | 5.05 | -55 | -26 | 25 |
| Right putamen | $< 0.001$ | 5.00 | 21 | 18 | -0.3 |
| Left insula | $< 0.001$ | 4.82 | -41 | -15 | -7 |
| Right medial occipital gyrus | 0.074 | 4.77 | 21 | -91 | -7 |
| Right insula | 0.016 | 4.70 | 42 | -15 | 18 |
| Precentral gyrus | 0.000 | 4.64 | -9 | -43 | -30 |
| Left thalamus | $< 0.001$ | 4.61 | -20 | -22 | 4 |
| Right medial temporal gyrus | 0.011 | 4.53 | 60 | -24 | 34 |
| Right thalamus | $< 0.001$ | 4.40 | 17 | -26 | 9 |
| Left putamen | 0.000 | 4.20 | -16 | 15 | 2 |
| Right inferior occipital gyrus | 0.000 | 4.18 | 42 | -84 | 2 |
| Right superior occipital gyrus | 0.007 | 4.01 | 12.0 | -49 | -53 |
| Left inferior occipital gyrus | 0.023 | 3.81 | -41 | -77 | 20 |

**Supplementary Table 2**, **related to Figure 3.** RSA searchlight polar location effects
